# Pan-lung cancer analysis using guided multi-omics factor analysis reveals cross-histology and within histology heterogeneity

**DOI:** 10.64898/2026.12.10.772814

**Authors:** Sareh AmeriFar, Zahra Moslehi, Olga Bogatyrova, Sven-Eric Schelhorn, Henoch Hong, Florian Buettner

## Abstract

Histological classification guides lung cancer diagnosis and treatment but does not fully capture molecular heterogeneity within and across histologies. We analyzed genomic and transcriptomic tumor profiles alongside real-world clinical, treatment, and survival data from 3,353 patients with lung adenocarcinoma, squamous cell carcinoma, or small cell lung cancer, with independent evaluation in 1,226 additional patients. Gene-set-guided multi-omics factor analysis identified biological programs shared across histologies while resolving heterogeneity within them. A neuroendocrine-high program, marked by high proliferation and an immune-cold microenvironment, encompassed nearly all small cell tumors but extended into subsets of the other histologies, and was associated with shorter survival. Conversely, a tertiary-lymphoid-structure-like immune program was associated with longer survival across all three histologies. Both remained prognostic after adjustment for clinical characteristics, immune composition, and treatment, and both were reproduced in the independent cohort. These findings identify clinically relevant molecular programs that cross histological boundaries and support molecular stratification as a complement to histology.

## 1 Introduction

Lung cancer remains the leading cause of cancer-related mortality worldwide, accounting for approximately 1.9 million deaths in 2024 [1]. Despite advances in detection and treatment, its clinical burden remains substantial; in the United States, 229,410 new lung cancer cases and 124,990 lung cancer-related deaths are projected for 2026 [2]. This persistent clinical burden underscores the need to better understand the biological heterogeneity underlying the disease. Histological classification remains central to diagnosis and treatment, with lung cancer broadly classified into small cell lung cancer (SCLC) and non-small cell lung cancer (NSCLC), including lung adenocarcinoma (LUAD) and lung squamous cell carcinoma (LUSC). These histologies differ substantially in their molecular characteristics, clinical behavior, and therapeutic management [3, 4]. However, histological classification can be affected by interobserver variability, particularly in morphologically heterogeneous or poorly differentiated tumors [5–7], and may not fully capture the biological heterogeneity of lung cancer. Substantial molecular and clinical heterogeneity exists within histological groups, influencing disease progression, treatment response, and the emergence of therapeutic resistance [8]. Conversely, biologically related molecular features may not be confined to a single histological group.

Large-scale molecular profiling studies have progressively resolved heterogeneity within the major lung cancer histologies (Table 1). Early transcriptional studies defined reproducible subtypes of LUSC and LUAD [9, 10], while subsequent large-scale studies profiled these tumors across multiple molecular layers, including somatic mutations, copy number alterations, gene expression, DNA methylation, and other molecular features [11, 12]. Despite the breadth of these data, several widely used LUAD and LUSC subtype classifications remained primarily transcriptionally defined rather than being derived through joint integration of the profiled molecular layers. SCLC has similarly been classified largely into subtypes defined by lineage-defining transcriptional regulators, including *ASCL1, NEUROD1, POU2F3*, and *YAP1* [13].

**Table 1:** Summary of major molecular classification studies across lung cancer types. Patient numbers refer to the discovery cohort used for clustering, combined with the validation cohort where one was reported.

| **Study** | **Histology** | **Data profiled** | **Classification basis** | **Key classification** | **Patients (n)** |
|---|---|---|---|---|---|
| Wilkerson et al. 2010 [9] | LUSC | Expr | Expr | Classical, basal, secretory, primitive | 438 |
| TCGA 2012 [11] | LUSC | Expr, mut, CNV, meth, miRNA | Expr | Refined expression subtypes [9] plus genomic landscape | 178 |
| Wilkerson et al. 2012 [10] | LUAD | Expr, mut, CNV, meth | Expr | Bronchioid, magnoid, squamoid | 620 |
| TCGA 2014 [12] | LUAD | Expr, mut, CNV, meth, miRNA, RPPA | Expr, mut | TRU, PI, PP | 230 |
| Rudin et al. 2019 [13] | SCLC | Expr | Expr | SCLC-A, SCLC-N, SCLC-P, SCLC-Y | 135 |
| Stewart et al. 2019 [14] | LUSC | Expr, prot, CNV, TES | Prot | Inflamed, redox, mixed | 108 |
| Gillette et al. 2020 [15] | LUAD | Expr, WES, WGS, miRNA, meth, prot, phospho, acetyl | Expr, prot, phospho, acetyl | C1 to C4 | 110 |
| Satpathy et al. 2021 [16] | LUSC | Expr, WES, WGS, miRNA, meth, prot, phospho, acetyl, ubiquityl | Expr, prot, phospho, acetyl, CNV | Basal-inclusive, classical, EMT-enriched, inflamed-secretory, proliferative-primitive | 108 |
| Song et al. 2024 [17] | NSCLC | Expr, WES, prot, phospho, acetyl | Prot, phospho, acetyl | Metabolic, alveolar-like, proliferative, hypoxic, immunogenic | 691 |
| Gong et al. 2025 [19] | LUAD | scRNA-seq, TCGA bulk RNA-seq | NMF on immune cell subset abundance | NMF-Mye, NMF-Treg, NMF-Teff, NMF-B, NMF-NK | 985 |

More recent proteogenomic studies have combined genomic, transcriptomic, proteomic, and post-translational information to resolve additional heterogeneity and potential therapeutic vulnerabilities within LUAD and LUSC [14–16]. Together, these studies demonstrate that tumors sharing the same histological diagnosis can occupy distinct molecular subtypes.

Despite these advances, molecular classification has been developed predominantly within individual histologies. Although this approach effectively resolves heterogeneity within a given histology, it cannot directly determine whether the underlying biological programs are histology-specific or extend across conventional histological boundaries. Joint analysis across histologies provides a complementary perspective by placing tumors within a common molecular framework in which shared and histology-associated programs can be evaluated directly. It also allows information to be shared across histologies, so that programs represented in multiple tumor types can be estimated from the broader cohort rather than from each histology separately, potentially improving their resolution and robustness. Notably, Song et al. extended integrated multi-omic analysis across LUAD and LUSC and identified molecular subtypes spanning NSCLC histologies [17]. In contrast, studies jointly analyzing SCLC and NSCLC within a common molecular framework remain rare, and these major lung cancer groups have largely been studied independently. Where SCLC and NSCLC have been compared, analyses have often been performed separately, followed by identification of overlapping molecular features [18]. Consequently, it remains unclear which molecular programs are shared across SCLC, LUAD, and LUSC, which are specific to individual histologies, and how these programs relate to genomic alterations and clinical outcomes.

Addressing this question requires integrating complementary molecular layers across histologies while preserving interpretable biological structure. Genomic profiling captures somatic alterations that shape the genetic architecture of tumors, whereas gene expression reflects biological states including lineage programs, proliferative activity, cellular plasticity, and interactions with the tumor microenvironment [20]. Tumor molecular features are also closely associated with the immune microenvironment, with genomic alterations and transcriptional states linked to differences in antitumor immunity and clinical outcome [21, 22]. Analyzing these layers jointly rather than separately can relate genomic alterations to the transcriptional and immune programs they accompany, revealing biological relationships that are not apparent from either modality alone [23, 24]. Anchoring the resulting programs to established biological knowledge further keeps them interpretable, so that the recovered structure can be related to known tumor biology rather than to abstract statistical components. When linked to real-world clinical, treatment, and survival information, these programs can then be evaluated for their prognostic relevance while accounting for therapies received in routine clinical practice.

Here, we jointly analyzed transcriptomic and genomic tumor profiles together with real-world clinical, treatment, and survival data from 3,353 patients with LUAD, LUSC, or SCLC, followed by independent evaluation in 1,226 additional patients. We applied MOGI (Multi-Omics data analysis with GIbbs sampling), a gene-set-guided multi-view factorization framework, to derive interpretable molecular programs within a common latent space across the three histologies. A neuroendocrine-high program, characterized by high proliferative activity and an immune-cold microenvironment, encompassed nearly all SCLC but extended into subsets of LUSC and LUAD, while a proliferative, squamous-lineage program was concentrated in LUSC. Although transcriptionally distinct, the two programs shared a set of recurrently altered genes, an overlap observable only through their joint estimation. A third program, with tertiary-lymphoid-structure-like features, was associated with longer survival across all three histologies. The same programs further resolved biologically distinct patient groups within SCLC and within LUSC, corresponding to established classifications, and their clinical associations were reproduced in an independent validation cohort. Together, these findings identify clinically relevant molecular programs that operate both across and within conventional lung cancer histologies, supporting molecular stratification as a complement to histological classification.

## 2 Results

### 2.1 A joint multi-omics representation of a real-world pan-lung cohort

The study cohort comprised 3,353 lung cancer patients from the Tempus real-world database with matching molecular and abstracted electronic health record data, covering 1,854 LUAD, 999 LUSC, and 500 SCLC patients (Fig. 1). For each patient, we integrated four molecular modalities, gene expression, CNV amplification, CNV deletion, and loss-of-function (LOF) alterations, together with clinical and treatment data abstracted from the electronic health record (Fig. 1). The clinical characteristics of the cohort, including patient demographics, disease characteristics, sample characteristics, and survival outcomes, are summarized in Table 2.

**Table 2:** Clinical characteristics of the discovery cohort.

| **Characteristic** | **LUAD (n=1,854)** | **LUSC (n=999)** | **SCLC (n=500)** | **Total (n=3,353)** |
|---|---|---|---|---|
| **Demographics** |  |  |  |  |
| Age at diagnosis, median (IQR) | 67 (61–74) | 69 (63–75) | 66 (61–72) | 68 (61–74) |
| **Sex** |  |  |  |  |
| Female | 927 (50.0) | 370 (37.0) | 256 (51.2) | 1,553 (46.3) |
| Male | 927 (50.0) | 629 (63.0) | 244 (48.8) | 1,800 (53.7) |
| **Race** |  |  |  |  |
| White | 1,325 (71.5) | 794 (79.5) | 341 (68.2) | 2,460 (73.3) |
| Black or African American | 261 (14.1) | 103 (10.3) | 36 (7.2) | 400 (11.9) |
| Asian | 101 (5.4) | 22 (2.2) | 4 (0.8) | 127 (3.8) |
| Other | 167 (9.0) | 64 (6.4) | 29 (5.8) | 260 (7.8) |
| Unknown | 0 (0.0) | 16 (1.6) | 90 (18.0) | 106 (3.2) |
| **Ethnicity** |  |  |  |  |
| Hispanic or Latino | 67 (3.6) | 24 (2.4) | 13 (2.6) | 104 (3.1) |
| Not Hispanic or Latino | 1,254 (67.6) | 684 (68.5) | 266 (53.2) | 2,204 (65.7) |
| Unknown | 533 (28.8) | 291 (29.1) | 221 (44.2) | 1,045 (31.2) |
| **Disease Characteristics** |  |  |  |  |
| **Stage** |  |  |  |  |
| Stage I | 32 (1.7) | 16 (1.6) | 3 (0.6) | 51 (1.5) |
| Stage II | 16 (0.9) | 20 (2.0) | 4 (0.8) | 40 (1.2) |
| Stage III | 279 (15.0) | 328 (32.8) | 49 (9.8) | 656 (19.6) |
| Stage IV | 1,211 (65.3) | 494 (49.4) | 353 (70.6) | 2,058 (61.4) |
| Unknown | 316 (17.0) | 141 (14.1) | 91 (18.2) | 548 (16.3) |
| **Metastatic status** |  |  |  |  |
| Metastatic | 1,276 (68.8) | 506 (50.7) | 386 (77.2) | 2,168 (64.7) |
| Pre-metastatic | 330 (17.8) | 365 (36.5) | 62 (12.4) | 757 (22.6) |
| Unknown | 248 (13.4) | 128 (12.8) | 52 (10.4) | 428 (12.8) |
| **Sample Characteristics** |  |  |  |  |
| **Sample source** |  |  |  |  |
| Primary tissue | 804 (43.4) | 638 (63.9) | 151 (30.2) | 1,593 (47.5) |
| Lymph node | 381 (20.6) | 137 (13.7) | 156 (31.2) | 674 (20.1) |
| Other tissue (metastatic) | 655 (35.3) | 208 (20.8) | 182 (36.4) | 1,045 (31.2) |
| Unknown/other<sup>†</sup> | 14 (0.8) | 16 (1.6) | 11 (2.2) | 41 (1.2) |
| **Survival Outcomes**<sup>\*</sup> |  |  |  |  |
| Evaluable patients | 1,842 (99.4) | 995 (99.6) | 492 (98.4) | 3,329 (99.3) |
| Deaths, n (%) | 879 (47.7) | 573 (57.6) | 312 (63.4) | 1,764 (53.0) |
| Median OS (KM), months (95% CI) | 19.4 (17.0–20.9) | 15.0 (14.0–16.6) | 12.9 (11.4–13.8) | 16.0 (15.1–17.0) |
| Median follow-up (rev. KM), months | 19.1 (18.1–20.3) | 20.6 (18.6–23.1) | 19.7 (17.7–23.3) | 19.4 (18.6–20.4) |

LUAD, lung adenocarcinoma; LUSC, lung squamous cell carcinoma; SCLC, small cell lung cancer; IQR, interquartile range; OS, overall survival; KM, Kaplan–Meier; CI, confidence interval.
<sup>†</sup>Unknown/other includes Blood (n=4, excluded from molecular analyses) and Unknown Site (n=37).
<sup>\*</sup>Survival outcomes computed on evaluable subset (n=3,329; patients with overall survival time >0 from initial diagnosis). Overall survival measured from date of initial diagnosis to death or last known contact. Smoking status was not available in this dataset.

**Fig 1:**
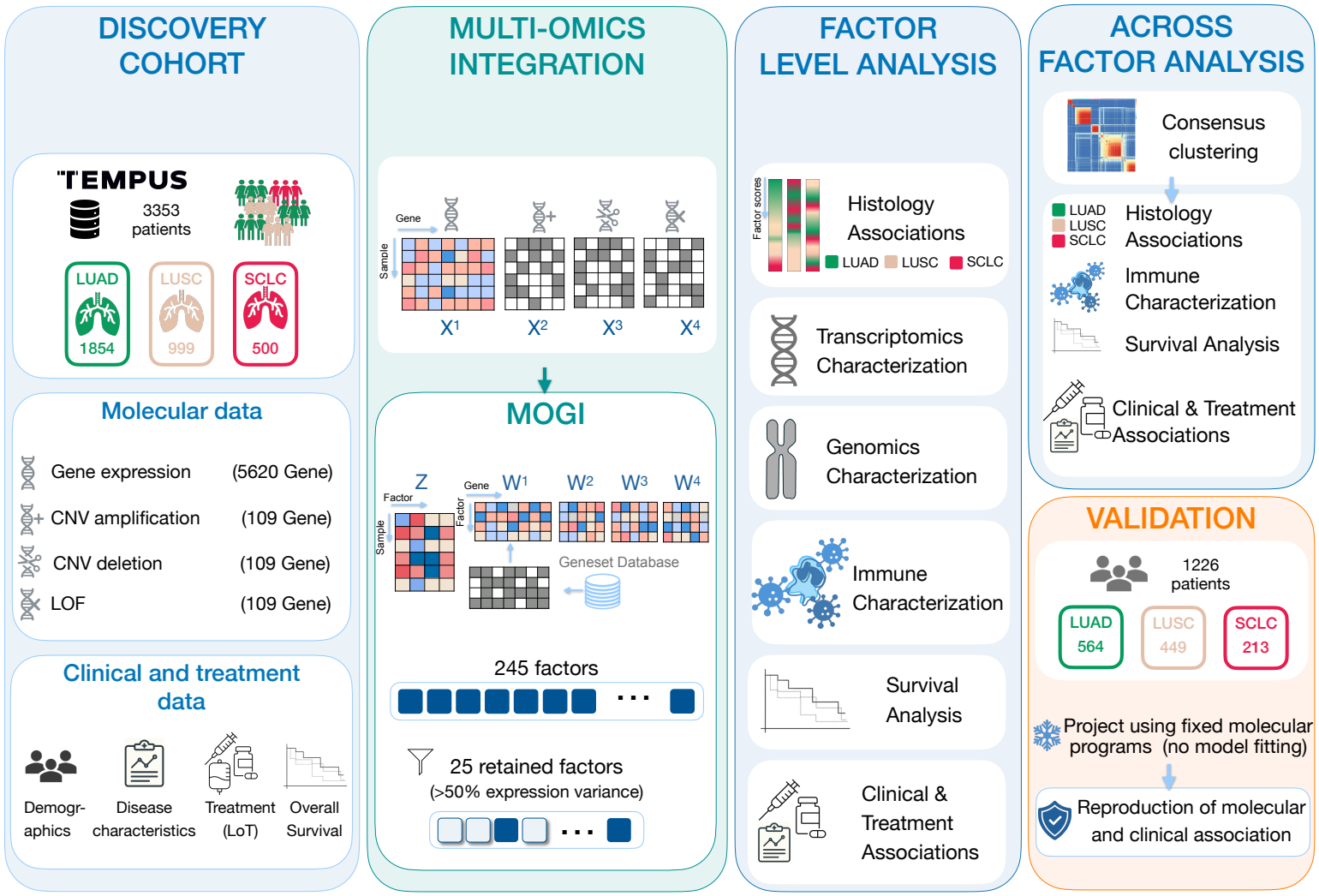
Study design and analysis workflow. Multi-omics and clinical data from a discovery cohort of 3,353 patients with LUAD, LUSC, or SCLC were integrated by MOGI under gene-set guidance, inferring a set of latent factors, each representing a molecular program with a score per patient. Of 245 candidate factors linked to specific programs, 25 were retained for downstream analysis (explaining more than 50% of the expression variance), with the three focal factors highlighted. Each retained factor was then characterized individually through its molecular, immune, and clinical associations, and the retained factor space was analyzed jointly by consensus clustering, with the resulting patient clusters characterized in the same way. Finally, the molecular programs learned in the discovery cohort were kept fixed and applied to an independent cohort of 1,226 patients without model refitting, to assess reproducibility of the molecular patterns and their clinical associations.

Applying MOGI to this cohort, we decomposed the molecular data into a set of latent factors. Each factor represents a molecular program, that is, a coordinated pattern of gene expression and genomic alteration recurring across patients. A factor has two readouts: each gene carries a weight, indicating how strongly it contributes to the program, and each patient carries a score, indicating how active the program is in that patient’s tumor. Patients with high scores for the same factor therefore share an underlying molecular program, such as pathway activation, immune signaling, or lineage-specific biology. The model was guided by 244 predefined gene sets, each seeding one factor, plus one additional factor left unguided so it could capture broad structure not described by any gene set [25], giving 245 factors in total. After fitting the model, 66 of the guided factors still reflected their seeding gene set, while the rest were reshaped by the data (see Section 4.3).

Factors are named by how much of their seeding gene set they retained. A factor that fully retained it is named after that gene set (e.g., *B_cells, EMT*); one that retained it only partially, where the gene set remained enriched but was no longer the top signal, carries a *Part*. prefix (e.g., *Part. P53*); and the single unguided factor is named *Uninformed* (Fig. 2). The seeding gene sets comprised cancer hallmark signatures [26] and a curated set of high-confidence, lung-cancer-associated signatures from the literature (Supplementary Table 1). Not every gene set is expected to be informative in a given cohort, since some describe biology that does not vary across these patients, applies to only a few, or overlaps with other sets. We therefore focused downstream analyses on the 25 factors that individually explained more than 50% of the variance in the expression modality (see Methods, Section 4.3). These factors were surveyed for associations with survival (Supplementary Fig. S1) and with clinical characteristics (Supplementary Fig. S2) before three were selected for detailed characterization.

**Fig 2:**
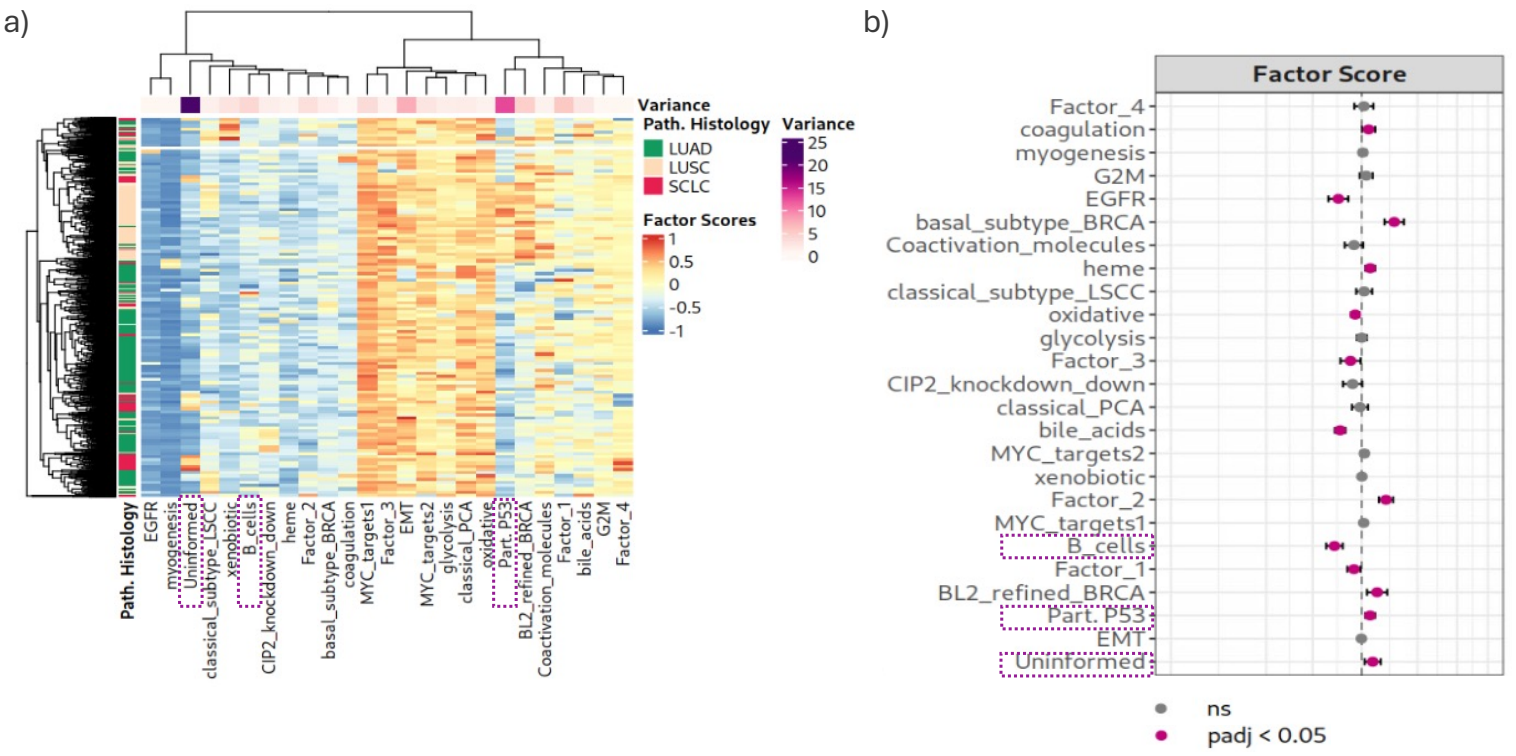
Overview of factor-level associations across lung cancer histologies. **a**, Heatmap of factor scores (rows, patients; columns, the 25 retained factors), annotated by histology as determined by pathology review (LUAD, LUSC, SCLC) and by each factor’s explained variance in the expression modality. Rows and columns are ordered by hierarchical clustering, and the three focal factors (*Uninformed, Part. P53, B_cells*) are highlighted. **b**, Forest plot of hazard ratios for each factor score from multivariable Cox proportional hazards models adjusted for age, sex, histology, tissue source, and disease stage. Only the factor-score coefficients are shown; the full models including all covariates are given in Supplementary Fig. S1a. Points are colored by significance (gray, ns; magenta, padj *<* 0.05).

Among these retained factors, three were selected based on their biological and clinical relevance and form the focus of this study. The *Uninformed* and *Part. P53* factors showed the highest explained variance among the 25 factors and were strongly associated with distinct histologies (Fig. 2a). The third factor, *B_cells*, also explained a substantial proportion of variance and was selected for its strong protective association with survival in Cox proportional hazards analysis (Fig. 2b, Supplementary Fig. S1a), representing a prognostic signature shared across lung cancer histologies. These three factors are characterized in detail in the following sections.

### 2.2 A neuroendocrine program shared across lung cancer histologies

Among the 25 retained factors, the *Uninformed* factor, the one factor not seeded with any gene set, explained the most variance and showed the strongest associations with histology and with survival. Because it started from no gene set, its biology was not defined in advance and had to be characterized post-hoc (i) from how factor scores stratify patients in terms of known histological subtypes and clinical phenotype and (ii) how factor weights were enriched in terms of specific molecular programs.

Splitting patients into high, medium, and low groups by *Uninformed* factor score (Fig. 3a) placed nearly all SCLC (493 of 500) in the high-score cluster, against only a minority of LUAD (176 of 1,854) and LUSC (449 of 999). The low-score cluster held a single SCLC patient alongside 99 LUSC and 1,018 LUAD, with the rest in the medium group. The highest *Uninformed* scores were almost exclusively SCLC, marking SCLC as the histology most strongly associated with this factor, even though the high-score cluster also draws in a share of LUSC and LUAD (Fig. 3a, h).

**Fig 3:**
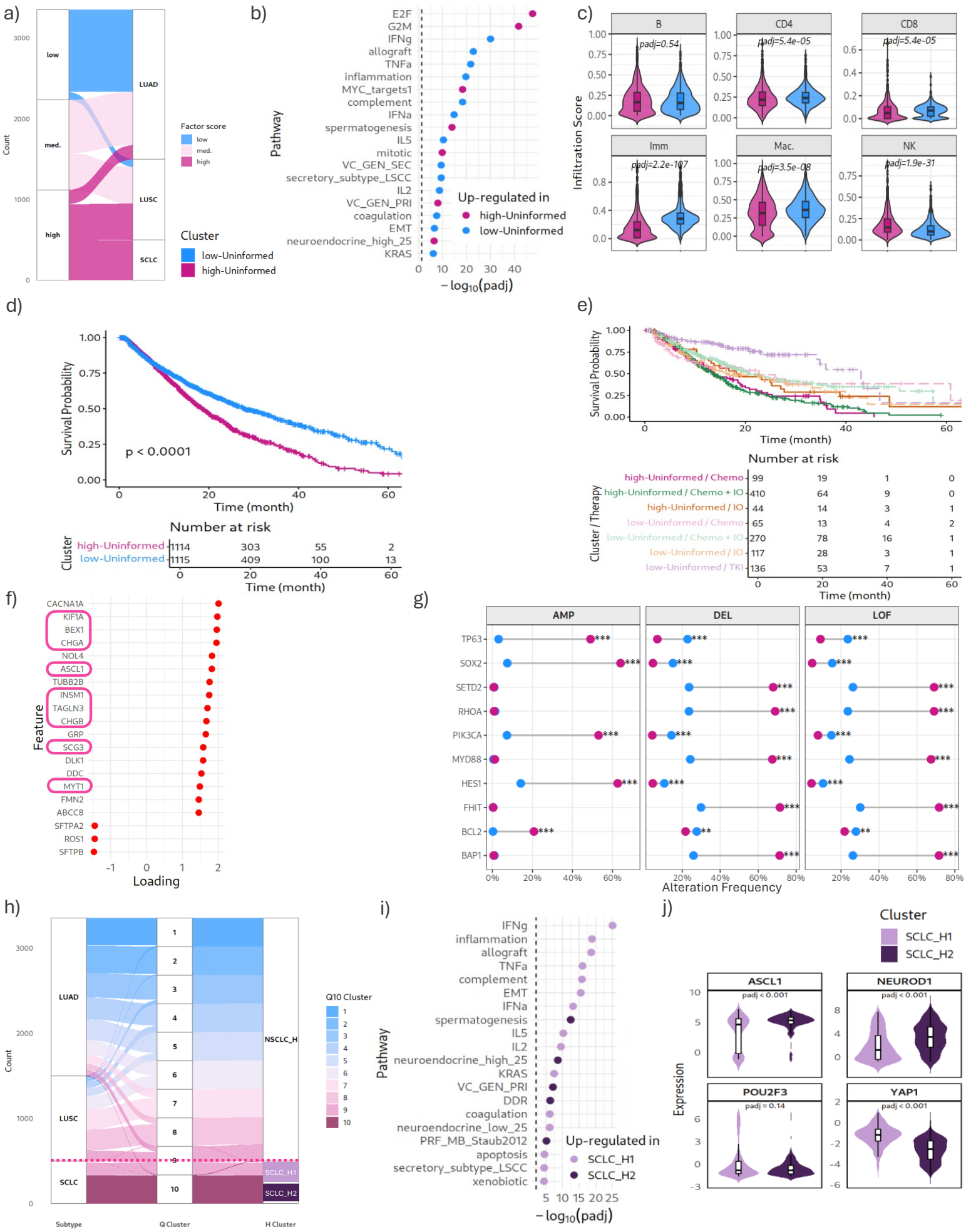
Characterization of the *Uninformed* factor and within-SCLC heterogeneity. **a**, Alluvial plot of *Uninformed* factor score groups (low, medium, high) across histologies. **b**, Gene set enrichment analysis (GSEA) comparing high- and low-score patients. **c**, Per-cell-type immune scores in the high- and low-score clusters, estimated by expression-based deconvolution. **d**, Kaplan–Meier overall survival curves for the high- and low-score clusters, with number-at-risk table. **e**, Kaplan–Meier overall survival curves stratified by cluster and therapy for patients with available treatment data, restricted to therapies represented in both clusters. **f**, Top-weighted genes of the factor in the expression modality; outlined genes belong to a neuroendocrine-high SCLC signature [27]. **g**, Alteration frequencies of the factor’s top-weighted genes in the high- and low-score clusters, shown separately for amplification, deletion, and loss-of-function. **h**, Alluvial plot linking histology (left) to *Uninformed* score quantile clusters (middle) and to hierarchical clusters (right); SCLC patients concentrate in the highest-scoring quantile clusters (below the dotted line), and hierarchical clustering of their factor scores separates them into SCLC_H1 and SCLC_H2. **i**, GSEA comparing SCLC_H1 and SCLC_H2. **j**, Expression of four SCLC lineage-defining transcription factors [13] in the two subgroups. ns, not significant; *, *p <* 0.05; **, *p <* 0.01; ***, *p <* 0.001.

To understand the molecular programs captured by this factor, we compared expression between high- and low-score patients and applied gene set enrichment analysis (GSEA) to the ranked genes (Fig. 3b). The high-score cluster was enriched for proliferative and neuroendocrine programs, including cell-cycle and MYC-driven pathways (E2F, G2M, MYC_targets1) and a neuroendocrine-high SCLC signature [27], while the low-score cluster enriched for immune and inflammatory programs (inflammation, TNF*α*, IFN*γ*, complement).

These programs could reflect histological composition rather than a shared axis, so we repeated the analysis within LUAD and within LUSC separately (Supplementary Fig. S3a, b). Concordance with the cross-histology result was high: in LUAD, 18 of the top 20 pathways were also in the cross-histology top 20, the remaining two significant but lower ranked. In LUSC, 17 of the top 20 overlapped, one more significant but lower ranked, and two not significant. The transcriptional programs distinguishing the clusters are therefore present within each histology, not a product of composition alone.

Immune scores from expression-based deconvolution differed between the clusters (Fig. 3c). CD4 T-cell, CD8 T-cell, macrophage, and overall immune scores (Imm._inf) were significantly lower in the high-score cluster, while NK cell scores were significantly higher. B-cell scores (B_inf) did not differ. The differences held within histology and in the same direction (Supplementary Fig. S3d). Within LUAD, NK cell (adjusted *p* = 9.6 × 10^−12^), CD4 T-cell (adjusted *p* = 9.3 × 10^−7^), overall immune (adjusted p = 8.7⨯10^−21^), and CD8 T-cell (adjusted *p* = 1.4⨯10^−2^) scores all differed significantly; within LUSC, overall immune (adjusted p = 2.7⨯10^−21^) and CD8 T-cell (adjusted p = 4.0⨯10^−4^) scores remained significant. The factor therefore captures immune biology beyond histological differences alone.

Consistent with these programs, the high-score cluster had significantly worse overall survival (Fig. 3d). Because its immune score was reduced (Fig. 3b, c), we asked whether the prognostic effect was independent of immune composition, using a multivariable Cox model adjusted for per-cell-type immune score, age, sex, and tissue source, with histology excluded to avoid collinearity with the factor score (Supplementary Fig. S3e). The factor score stayed significantly associated with survival (HR ≈1.11, *p <* 0.001), so its prognostic value is not explained by immune score alone. The association with survival was also examined in relation to recorded treatment.

In treatment-stratified analyses (Fig. 3e, Supplementary Fig. S3f), the high-score group showed poorer survival within chemotherapy, immunotherapy, and combination-treatment groups. Recorded therapies and their grouping into treatment classes are shown in Supplementary Fig. S13. Because patients with available therapy information were all stage 4, stage was uninformative in this subset. In a multivariable Cox model including recorded treatment class as a covariate (Supplementary Fig. S3g), the factor score remained significantly associated with survival (HR≈1.12, *p <* 0.001). Thus, the prognostic association persisted after adjustment for recorded treatment class in the treatment-annotated stage 4 subset.

Turning to the factor’s molecular drivers, 9 of its 20 highest-weighted expression genes belonged to a 25-gene neuroendocrine-high SCLC signature [27] (Fig. 3f). The single highest-weighted gene, *CACNA1A*, is not part of canonical neuroendocrine pathways, but a recent study [28] linked it to fetal lung neuroendocrine programs in SCLC, and consistent with this the fetal lung neuroendocrine pathway was significantly enriched in the high-score cluster.

To examine which genomic alterations characterized the factor, we took the genes most strongly associated with it across the amplification, deletion, and loss-of-function modalities (Section 4.4.3). Their alteration frequencies differed extensively between clusters across all three modalities (Fig. 3g), concentrated in the high-score, neuroendocrine-high, immune-cold cluster. This cluster showed more frequent amplification of *TP63, SOX2* (an SCLC and neuroendocrine-high marker [29]), *PIK3CA* (a recurrent SCLC alteration [30]), *HES1*, and *BCL2* (a recognized SCLC feature [31]), together with more frequent deletion or loss-of-function (LOF) of *SETD2* (whose loss rewires oxidative metabolism and mTORC1 signaling, a targetable vulnerability in lung cancer [32]), *RHOA, MYD88, FHIT* (a frequently lost tumor suppressor across cancers including lung [33]), and *BAP1*.

In the high-score cluster, LUAD, LUSC, and SCLC patients all showed the same pattern relative to their own low-score baselines, elevated amplification of the amplified genes and more frequent deletion or LOF of the lost genes (Supplementary Fig. S3h). Absolute amplification frequencies were highest in LUSC and lowest in LUAD, except for *BCL2*, which was more frequent in SCLC. Across the deletion and LOF genes, frequencies were closely comparable between LUSC and SCLC and lower in LUAD. The low-score cluster, almost entirely LUAD and LUSC, showed uniformly lower frequencies throughout. The genomic enrichment is therefore not driven by a single histology but follows a concordant pattern across all three, with the same genes altered in the same order in each.

Expression was largely concordant with alteration direction (Supplementary Fig. S3i), amplified genes expressed higher in the high-score cluster and deleted or LOF genes expressed lower. Two exceptions stood out. *BAP1* and *SETD2*, both more frequently deleted or LOF in the high-score cluster, showed no expression difference.

*TP63* amplification was present in both LUSC and SCLC high-score patients (42% of SCLC), but its effect on expression depended on histology. In LUSC, amplified patients expressed *TP63* more highly than non-amplified patients (median 4.34 vs. 3.63); in SCLC, amplification did not change expression (median −2.49 vs. −2.63), which stayed low regardless. Even amplified SCLC patients expressed *TP63* far below non-amplified LUSC patients, so the difference was governed by histology rather than amplification.

Taken together, the four layers describe one coordinated program. The high-score cluster was neuroendocrine-high and proliferative with low immune scores, an immune-cold, proliferative phenotype supported independently by pathway enrichment and deconvolution, and it carried significantly worse survival. The survival association persisted after adjustment for estimated immune composition and, in the treatment-annotated subset, after adjustment for recorded treatment class. Its recurrent amplifications and tumor-suppressor losses, including established SCLC features, followed the same partition, accompanying the program without necessarily driving it. Critically, these molecular patterns were also observed within LUAD and LUSC, supporting that the program was not solely attributable to differences in histological composition.

This phenotype is well characterized in SCLC, where it defines the aggressive neuroendocrine-high phenotype, but our results show it is not confined to SCLC. Although most concentrated there, the same program distinguishes a subset of LUSC and LUAD patients and carries the same poor prognosis within each. The *Uninformed* factor therefore identifies a cross-histology axis of neuroendocrine-associated aggressiveness that histological classification alone does not capture. Given the near-uniform assignment of SCLC to the high-score cluster, we next examined whether this uniformity concealed further structure.

#### 2.2.1 Neuroendocrine-high and neuroendocrine-low subgroups within SCLC

Restricting to SCLC patients in the highest *Uninformed* score quantiles and clustering their factor scores hierarchically split them into two subgroups, SCLC_H1 and SCLC_H2 (Fig. 3h).

Projecting the SCLC expression data with UMAP (Supplementary Fig. S4a), the two subgroups separated along the first dimension, SCLC_H2 toward the left and SCLC_H1 toward the right. A small island of points set apart from the main body consisted almost entirely of liver-biopsy samples, indicating that it reflects biopsy site rather than a tumor-intrinsic program (Supplementary Fig. S4b). Because the subgroups were defined from factor scores integrating expression and genomic alterations, full separation in an expression-only projection is not expected. That they nonetheless occupy largely distinct regions indicates the factor aligns with a dominant axis of transcriptional variation rather than a minor one.

Differential expression and GSEA between the subgroups (Fig. 3i) showed they differ mainly in neuroendocrine activity. SCLC_H2 was enriched for the neuroendocrine-high SCLC program [27] with DNA-damage-response and proliferation signatures [34], consistent with the proliferative nature of neuroendocrine SCLC, while SCLC_H1 was enriched for the neuroendocrine-low SCLC program [27] with immune and inflammatory pathways (IFN*γ*, IFN*α*, TNF*α*, complement, IL2, IL5), an EMT signature, and KRAS signaling. The inverse relation between proliferation, higher in SCLC_H2, and interferon activity, higher in SCLC_H1, matches the trade-off described for this proliferation signature [34]. As in the high-versus-low comparison, the fetal lung neuroendocrine pathway [28] was again enriched in SCLC_H2.

SCLC is commonly classified by four lineage-defining transcription factors [13], which we compared across the subgroups (Fig. 3j). *ASCL1, NEUROD1*, and *YAP1* differed significantly (adjusted *p <* 0.001), while *POU2F3* did not (adjusted *p* = 0.14). *ASCL1* and *NEUROD1* were elevated in SCLC_H2, consistent with a neuroendocrine-high identity, whereas *YAP1* was higher in SCLC_H1, consistent with a neuroendocrine-low, inflamed phenotype. These patterns link the two subgroups to the established transcription-factor taxonomy of SCLC.

Immune scores matched the pathway results (Supplementary Fig. S4c). SCLC_H1 had significantly higher overall immune and macrophage scores, while SCLC_H2 was immune-cold. CD8 T-cell scores did not differ (adjusted *p* = 0.29), whereas CD4 T-cell and NK scores were higher in SCLC_H2, reflecting the compositional nature of the deconvolution estimates rather than greater absolute immune presence. Alteration frequencies of the top-weighted genes also differed across all three modalities (Supplementary Fig. S4d), though less sharply than in the high-versus-low comparison, with SCLC_H2 showing more frequent amplification of *TP63, SOX2, PIK3CA, HES1*, and *BCL2* and more frequent deletion or LOF of *SETD2, RHOA, MYD88, FHIT*, and *BAP1*.

SCLC_H2 is therefore a neuroendocrine-high, immune-cold subgroup enriched for proliferation and DNA-damage response, corresponding to the *ASCL1*/*NEUROD1*-defined SCLC-A/N subtype, whereas SCLC_H1 is a neuroendocrine-low, immune-active subgroup with interferon and inflammatory signaling and elevated *YAP1*, corresponding to the SCLC-Y subtype [13]. SCLC_H2 carried the more altered genomic profile, though less sharply than the broader high- and low-score clusters. The two subgroups did not differ significantly in overall survival, indicating that the neuroendocrine-high and neuroendocrine-low distinction, although molecularly and immunologically clear, was not associated with a survival difference in this cohort.

### 2.3 A LUSC-concentrated proliferative and squamous-lineage program

The second focal factor, *Part. P53*, was seeded with the Hallmark P53 gene set [26] and showed the second-highest explained variance among the 25 retained factors.

Dividing patients into high, medium, and low groups by *Part. P53* score placed nearly all LUSC patients (929 of 999) in the high-score cluster and only seven in the low-score cluster. Smaller numbers of LUAD (147 of 1,854) and SCLC (42 of 500) patients also fell in the high-score cluster, while the low-score cluster was largely LUAD and SCLC (893 LUAD, 218 SCLC, 7 LUSC). The factor therefore discriminates LUSC from the other histologies at the cohort level (Fig. 4a).

**Fig 4:**
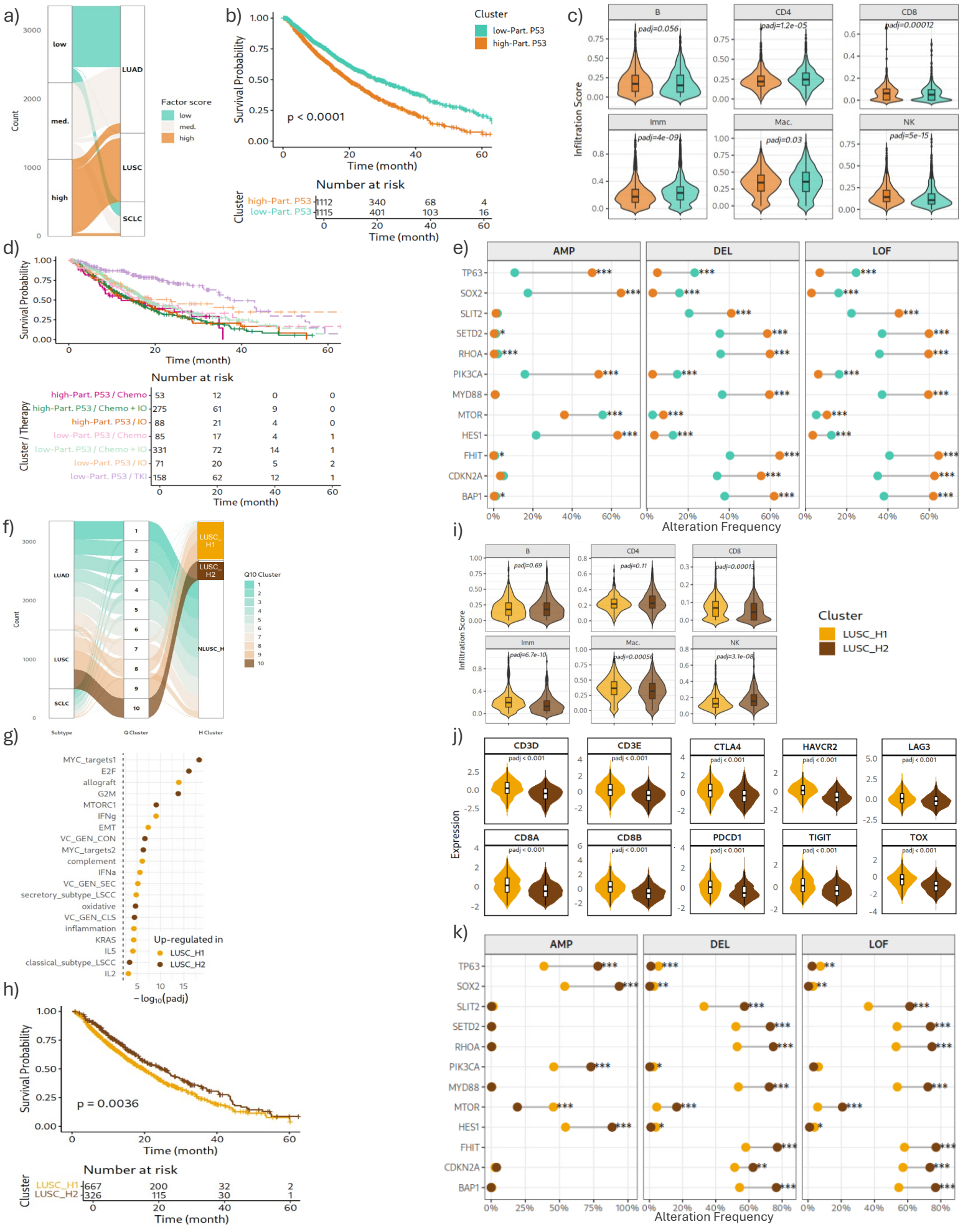
Characterization of the *Part. P53* factor and within-LUSC heterogeneity. **a**, Alluvial plot of *Part. P53* factor score groups (low, medium, high) across histologies. **b**, Kaplan–Meier overall survival curves for the high- and low-score clusters, with number-at-risk table. **c**, Per-cell-type immune scores in the high- and low-score clusters, estimated by expression-based deconvolution. **d**, Kaplan–Meier overall survival curves stratified by cluster and therapy for patients with available treatment data, restricted to therapies represented in both clusters. **e**, Alteration frequencies of the factor’s top-weighted genes in the high- and low-score clusters, shown separately for amplification, deletion, and loss-of-function. **f**, Alluvial plot linking histology (left) to *Part. P53* score quantile clusters (middle) and to hierarchical clusters (right); hierarchical clustering of LUSC patients separates them into LUSC_H1 and LUSC_H2. **g**, GSEA comparing LUSC_H1 and LUSC_H2. **h**, Kaplan–Meier overall survival curves for the two LUSC subgroups, with number-at-risk table. **i**, Per-cell-type immune scores in LUSC_H1 and LUSC_H2. **j**, Expression of T-cell identity markers (*CD3D, CD3E, CD8A, CD8B*) and canonical T-cell exhaustion markers (*CTLA4, HAVCR2, LAG3, PDCD1, TIGIT, TOX*) in the two subgroups. **k**, Alteration frequencies of the factor’s top-weighted genes in LUSC_H1 and LUSC_H2, shown separately for amplification, deletion, and loss-of-function. ns, not significant; *, *p <* 0.05; **, *p <* 0.01; ***, *p <* 0.001.

We characterized *Part. P53* with the same analyses used for the *Uninformed* factor. Survival, immune score, and genomic alteration are shown in Fig. 4b–e.

Gene set enrichment analysis of the high- versus low-score expression comparison (Supplementary Fig. S5a) showed the high-score cluster enriched for proliferative and metabolic programs, most strongly MYC targets, together with MTORC1 signaling, cell-cycle programs (E2F, G2M), TNF*α* signaling, and an EMT signature. Squamous lineage signatures were also enriched, including a basal LUSC signature and a curated set of cell adhesion and epidermal development genes overexpressed in the LUSC basal subtype. The seeding P53 signature remained enriched but was no longer the top-ranked pathway, which is why the factor is designated *Part. P53*.

The high-score cluster had significantly worse overall survival (Fig. 4b). Immune scores differed between the clusters (Fig. 4c), with higher CD8 T-cell and NK cell scores in the high-score cluster and higher CD4 T-cell and overall immune scores (Imm._inf) in the low-score cluster. Within-histology testing localized the immune signal more narrowly than for the *Uninformed* factor. Within LUAD, NK cell and CD8 T-cell scores differed significantly, and within SCLC only the overall immune score did (Supplementary Fig. S5b, c). In a Cox model adjusted for immune scores, stage, tissue, age, and sex, with histology excluded to avoid collinearity (Supplementary Fig. S5d), the factor score stayed significant, and overall immune score was independently protective. The effect held under treatment adjustment as well. Across treatment categories (Fig. 4d, Supplementary Fig. S5e), the high-score cluster remained the worse-surviving group, and with therapy added as a covariate (Supplementary Fig. S5f) the factor score stayed significant. Targeted therapy carried a strongly protective coefficient in this model (HR≈0.51), but this reflects the concentration of driver-positive LUAD among low-score patients rather than an effect of the factor.

The genomic contrast between clusters was extensive (Fig. 4e). The LUSC-enriched high-score cluster showed more frequent amplification of *TP63* and *SOX2* (co-amplified squamous markers driving squamous differentiation [11]), *PIK3CA* (a recurrent LUSC driver linked to altered immune correlates [35]), and *HES1*, together with more frequent deletion or loss-of-function (LOF) of *SLIT2, SETD2* (a tumor suppressor in the chromosome 3p region most frequently deleted in LUSC [35]), *RHOA, MYD88, FHIT* (downregulated and altered in LUSC, correlating with stage [36]), *CDKN2A* (the CDKN2A/RB1 pathway is altered in 72% of LUSC tumors [11]), and *BAP1*, while the low-score cluster showed amplification of *MTOR*.

The histology-stratified pattern, however, differs from the *Uninformed* factor (Supplementary Fig. S5g). Within the high-score cluster, LUSC and SCLC both showed elevated amplification of *TP63, SOX2, PIK3CA*, and *HES1* relative to LUAD, at somewhat higher frequency in LUSC, and closely comparable deletion or LOF of *SLIT2, SETD2, RHOA, MYD88, FHIT*, and *BAP1*; LUAD carried the same alterations at lower but still substantial frequencies. In the low-score cluster, almost entirely LUAD and SCLC, LUAD frequencies fell uniformly while SCLC retained high frequencies comparable to the high-score cluster.

Only *CDKN2A* and *MTOR* departed from the expected relationship between alteration and expression (Supplementary Fig. S5h).

Comparing the top-altered genes across the two factors, nine were shared between the *Uninformed* and *Part. P53* high-score clusters, namely *TP63, SOX2, PIK3CA, HES1, SETD2, RHOA, MYD88, FHIT*, and *BAP1*. Both high-score clusters were proliferative and carried worse survival, so this shared alteration set accompanies an aggressive state present in both programs rather than the biology of either histology alone.

*Part. P53* is therefore a strong cohort-level discriminator of LUSC, with worse prognosis, differences in immune composition, and extensive genomic alteration in its high-score cluster. Its survival association persisted after adjustment for immune scores and clinical covariates and, in the treatment-annotated subset, after adjustment for recorded treatment class. Its genomic signature, however, tracks histology more than cluster assignment. SCLC patients carried these alterations at high frequency whether or not they fell in the high-score cluster, while LUAD frequencies dropped sharply in the low-score cluster. This contrasts with the *Uninformed* factor, whose alteration pattern separated high- from low-score patients within each histology. Its immune differences are likewise more localized than the broadly recurring immune signal of the *Uninformed* factor. *Part. P53* therefore represents a proliferative, squamous-lineage program centered on LUSC, the histology-concentrated counterpart to the cross-histology neuroendocrine program captured by the *Uninformed* factor.

#### 2.3.1 Classical and secretory subgroups within LUSC

Clustering the LUSC patients on their factor scores split them into two subgroups, LUSC_H1 and LUSC_H2 (Fig. 4f). In the UMAP projection of the LUSC expression data (Supplementary Fig. S6a), the two subgroups were partially separated, again consistent with subgroups defined from multi-view factor scores rather than expression alone. As in the SCLC projection, a small island set apart from the main body consisted almost entirely of liver-biopsy samples, reflecting sample origin rather than tumor biology (Supplementary Fig. S6b).

The subgroups map onto the known LUSC taxonomy. GSEA (Fig. 4g) found LUSC_H1 enriched for immune and inflammatory pathways (IL2, IL5, inflammation, IFN*α*, complement, IFN*γ*, allograft), EMT, KRAS signaling, and the secretory LUSC signature [9], and LUSC_H2 enriched for proliferative programs (MYC_targets1, MYC_targets2, E2F, G2M, MTORC1), oxidative phosphorylation, and the classical LUSC signature [9]. LUSC_H1 thus corresponds to the secretory subtype and LUSC_H2 to the classical subtype, and the two differed significantly in survival (*p* = 0.0036; Fig. 4h), with the classical LUSC_H2 surviving better.

That survival gap was notable because the worse-surviving LUSC_H1 subgroup had higher immune scores (Fig. 4g and i), including significantly higher CD8 T-cell, overall immune, and macrophage scores, lower NK cell scores, and no difference in B-cell or CD4 T-cell scores. Consistent with greater T-cell representation, *CD3D, CD3E, CD8A*, and *CD8B* were all significantly higher in LUSC_H1. However, all six examined exhaustion-associated genes, *CTLA4, HAVCR2* (TIM-3), *LAG3, PDCD1* (PD-1), *TIGIT*, and *TOX*, were also significantly upregulated in LUSC_H1 (adjusted *p <* 0.001; Fig. 4j). Thus, LUSC_H1 exhibited a T-cell-inflamed, exhaustion-marker-high expression profile, consistent with T-cell dysfunction despite greater immune-cell representation. This immune state provides a potential explanation for the coexistence of higher immune scores and worse survival in LUSC_H1, although bulk expression cannot establish functional T-cell exhaustion or its causal relationship with outcome. The survival difference was not explained by estimated immune-cell composition alone. In a Cox model adjusted for immune scores, stage, and sex (Supplementary Fig. S6c), cluster assignment remained significantly associated with survival (HR = 0.79 for LUSC_H2 relative to LUSC_H1, *p <* 0.05), while higher CD8 T-cell score was independently associated with lower mortality risk (HR = 0.16, *p <* 0.05). Thus, the survival difference between LUSC_H1 and LUSC_H2 persisted after accounting for estimated immune-cell abundance, consistent with additional differences in immune functional state or other molecular features contributing to outcome.

Genomically the subgroups diverged sharply (Fig. 4k). The classical LUSC_H2 carried near-universal *SOX2* and *HES1* amplification, high-frequency *TP63* amplification (*SOX2* and *TP63* cooperation defines the classical squamous lineage state of LUSC [37]), and *PIK3CA* amplification, together with substantially more frequent deletion or LOF across a broad set of tumor suppressors and chromatin regulators (*SLIT2, SETD2, RHOA, MYD88, FHIT, CDKN2A, BAP1*), while the secretory LUSC_H1 showed more frequent *MTOR* amplification but was overall less altered. At the transcriptional level, only *CDKN2A* departed from its alteration direction, being more frequently deleted or LOF in LUSC_H2 yet expressed higher there (Supplementary Fig. S6d).

Despite the more frequent alterations among these selected factor-associated genes in LUSC_H2, this subgroup showed better survival. Together with the immune findings, this suggests that the relationship between factor-associated genomic alterations and outcome differs according to the accompanying immune state.

### 2.4 A TLS-like prognostic program shared across lung cancer histologies

The third focal factor, *B_cells*, was seeded with the 11-gene B-cell functional signature from the Bagaev pan-cancer tumor microenvironment classification [38]. It retained this signature, the annotated B-cell genes ranking among its highest-weighted features, but grew well beyond it.

Its top-weighted expression genes (Fig. 5a) fell into two groups. The highest-weighted annotated genes, *MS4A1* (CD20), *BLK, JCHAIN, CD79A, CR2, CD19, CD22, CD79B, STAP1*, and *TNFRSF13B*, are canonical B-cell markers, confirming the signature was kept. Alongside them, the factor recruited genes absent from the original B-cell signature, including *CCL19*, a chemokine that organizes T and B cells into lymphoid aggregates, the T-cell receptor component *CD3D*, the T-cell signaling molecules *CD2* and *ZAP70*, the Fc-receptor members *FCMR* and *FCRL5*, and the lymphoid transcription factor *IKZF3*.

**Fig 5:**
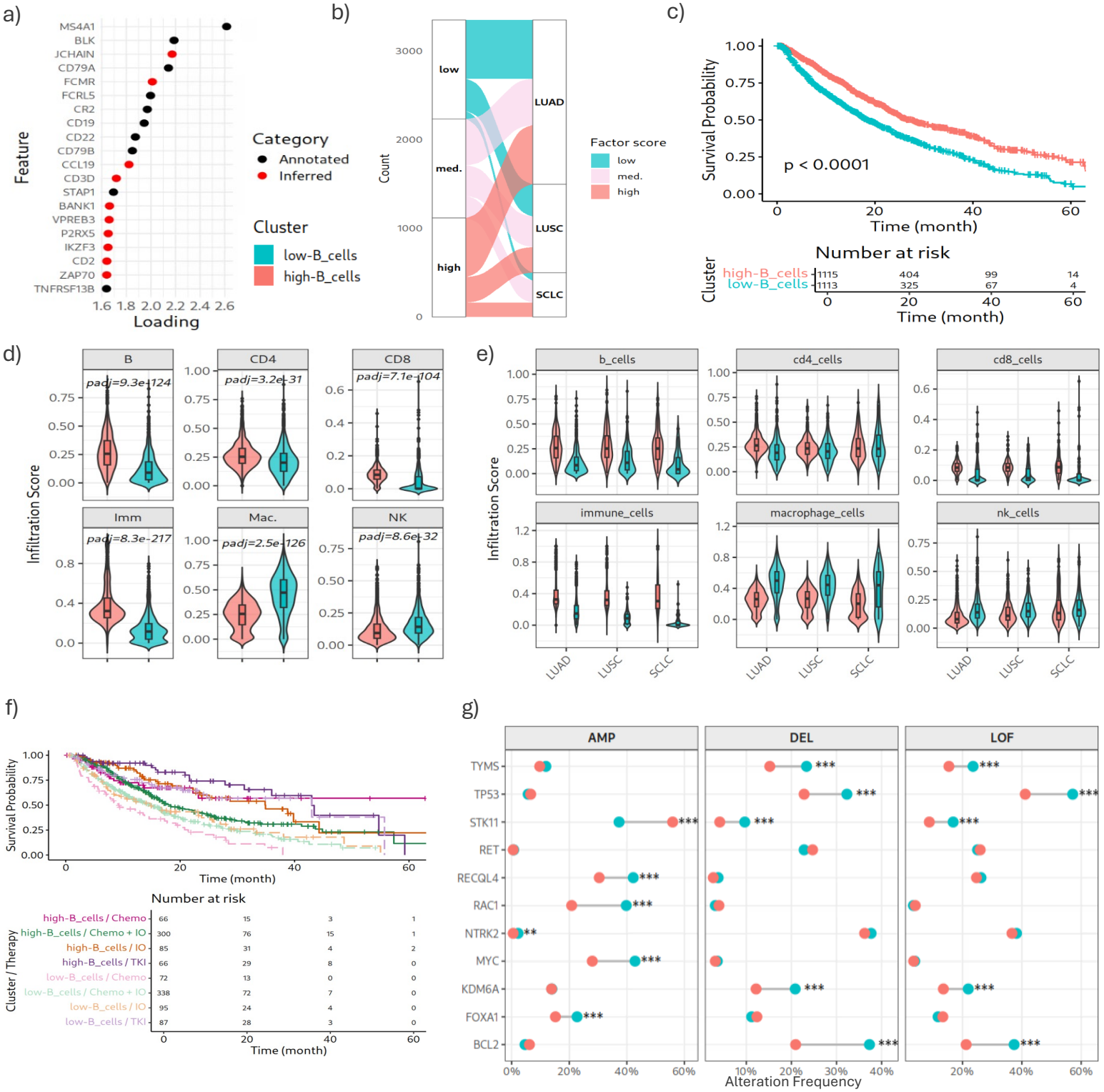
Characterization of the *B_cells* factor. **a**, Top-weighted genes of the factor in the expression modality; annotated genes (black) belong to the seeding B-cell signature [38], while inferred genes (red) were recruited by the model without prior guidance. **b**, Alluvial plot of *B_cells* factor score groups (low, medium, high) across histologies. **c**, Kaplan–Meier overall survival curves for the high- and low-score clusters, with number-at-risk table. **d**, Per-cell-type immune scores in the high- and low-score clusters, estimated by expression-based deconvolution. **e**, Per-cell-type immune scores stratified by cluster and histology. **f**, Kaplan–Meier overall survival curves stratified by cluster and therapy for patients with available treatment data. **g**, Alteration frequencies of the factor’s top-weighted genes in the high- and low-score clusters, shown separately for amplification, deletion, and loss-of-function. ns, not significant; *, *p <* 0.05; **, *p <* 0.01; ***, *p <* 0.001.

This co-loading of B-cell markers with T-cell signaling genes and lymphoid-organizing chemokines is characteristic of tertiary lymphoid structures (TLS), organized intratumoral lymphoid aggregates associated with effective antitumor immunity and favorable prognosis across cancer types [39–41]. Because these genes were absent from the seeding signature and recovered from the data alone, they illustrate MOGI extending a seeded gene set toward a coherent emergent program.

Unlike the *Uninformed* and *Part. P53* factors, whose highest scores were associated with a single histology, the *B_cells* factor showed no such association, its high- and low-score clusters each holding substantial numbers of LUAD, LUSC, and SCLC patients (Fig. 5b). This factor therefore captures a program shared across histologies rather than one tied to a particular histology.

The high-score cluster had significantly better overall survival (*p <* 0.0001; Fig. 5c), the reverse of the *Uninformed* and *Part. P53* factors, whose high-score clusters carried worse outcome.

Immune scores from expression-based deconvolution separated the clusters (Fig. 5d). The high-score cluster had significantly higher B-cell, CD4 T-cell, CD8 T-cell, and overall immune scores, while macrophage and NK cell scores were higher in the low-score cluster. This split, lymphoid scores high in the high-score group and myeloid and innate scores high in the low-score group, fits the TLS-like reading, since tertiary lymphoid structures are defined by organized lymphoid aggregates rather than innate populations. The pattern held within each histology, LUAD, LUSC, and SCLC all showing higher lymphocyte scores in the high-score cluster (Fig. 5e, Supplementary Fig. S7a), confirming a cross-histology immune program.

Given this strong immune association, we tested whether the prognostic effect was independent of immune score. In a multivariable Cox model adjusted for per-cell-type immune score, histology, stage, tissue, age, and sex (Supplementary Fig. S7b), the factor score stayed significantly protective (HR ≈0.76, *p <* 0.001); histology could be included here because, unlike the *Uninformed* and *Part. P53* factors, this program is not tied to a single histology. Estimated B-cell abundance (B_inf) took

the opposite sign in the same model, higher B-cell abundance being associated with worse survival after adjustment for the factor (HR≈2.4, *p <* 0.001). The factor score and B-cell abundance were only moderately correlated (*r≈*0.5, pairwise VIF≈1.33), so the opposing signs are unlikely to be explained by collinearity between these two variables alone and could reflect underlying biological differences. The TLS-like interpretation resolves the paradox. The factor measures organized, functional lymphoid immunity, which is protective, whereas the deconvolution estimate measures raw B-cell abundance regardless of spatial organization or functional state. Once the organized program is accounted for, residual B-cell abundance may reflect disorganized or non-functional B cells, which are not protective. The factor therefore separates the quality of the B-cell response from its quantity.

The association with survival was also examined in relation to recorded treatment. Within each treatment category (Fig. 5f, Supplementary Fig. S7c), the high-score group retained its survival advantage, including among immunotherapy-treated patients. In a multivariable Cox model including recorded treatment class as a covariate (Supplementary Fig. S7d), the factor score remained significantly associated with lower mortality risk (HR≈0.75, *p <* 0.001). Among low-score patients, only the targeted-therapy group showed favorable outcomes, tracking driver-positive LUAD rather than the factor. Together, these analyses support the *B_cells* factor as a prognostic marker whose association with survival persisted after adjustment for recorded treatment class in the treatment-annotated subset.

Alteration frequencies of the factor’s top-weighted genes (Fig. 5g) showed a higher burden of immune-relevant alterations in the low-score, immune-cold cluster. *STK11* amplification was substantially more frequent in the high-score cluster, while its deletion and loss-of-function (LOF) events were modestly but significantly more frequent in the low-score cluster. *STK11* (LKB1) loss is among the best-established drivers of an immune-cold microenvironment in NSCLC, marked by reduced CD8 infiltration, low PD-L1, and primary resistance to PD-1/PD-L1 blockade [42–44], consistent with its enrichment in the worse-surviving group. The low-score cluster also carried more frequent deletion or LOF of *TYMS, TP53, KDM6A*, and *BCL2*, and amplification of *RECQL4, RAC1, MYC*, and *FOXA1*.

Several of these converge on documented immunosuppressive mechanisms. *MYC* amplification upregulates PD-L1 and CD47 [45], *KDM6A* regulates immune composition in the tumor microenvironment in both small cell and non-small cell lung cancer [46], *RECQL4* amplification suppresses cGAS-STING signaling and thereby limits dendritic cell maturation and CD8 T-cell infiltration [47], and *RAC1* amplification has been linked to Th2- and macrophage-skewed immunosuppressive infiltration and T-cell exhaustion [48].

Two genes departed from the expected relationship between alteration and expression (Supplementary Fig. S7e). *TYMS*, more frequently deleted or LOF in the low-score cluster, was not expressed lower there, and *FOXA1*, amplified in the high-score cluster, showed no expression difference.

Taken together, the transcriptional, immune, survival, and genomic analyses characterize *B_cells* as a cross-histology prognostic program distributed across LUAD, LUSC, and SCLC. The factor extends beyond its seeded B-cell signature to recruit T-cell signaling components and the lymphoid-organizing chemokine *CCL19*, and its high-score cluster is enriched for lymphocyte scores in every histology. Its association with favorable survival persisted after adjustment for immune scores and clinical covariates and, in the treatment-annotated subset, after adjustment for recorded treatment class, supporting prognostic information beyond estimated immune-cell abundance alone. Genomic alterations contributed a smaller share of this factor’s variance, but several enriched in the immune-cold low-score cluster, notably *STK11* loss, are consistent with established immunosuppressive mechanisms in lung cancer.

### 2.5 Reproducibility of the molecular programs in an independent cohort

To test whether the molecular programs identified in the discovery cohort were reproducible in an independent population, we analyzed a separate Tempus data release comprising 1,226 lung cancer patients (564 LUAD, 449 LUSC, and 213 SCLC), with no patient overlap with the discovery cohort. Rather than refitting the model, we fixed those programs and projected each independent patient onto them to obtain factor scores. The independent cohort therefore contributed no information to model fitting and served solely to evaluate the reproducibility of the previously identified molecular programs.

We then combined the projected independent-cohort scores with the discovery-cohort scores across all 25 retained factors and clustered the pooled patients hierarchically (Fig. 6a). The pooled data recovered the same block structure seen in the discovery cohort, and patients from the two cohorts were interleaved throughout the dendrogram rather than separating by cohort of origin. Independent-cohort patients therefore fell into the molecular groups already defined in the discovery cohort, indicating that the retained factors describe both cohorts consistently and that the shared structure is not a cohort-specific batch effect.

**Fig 6:**
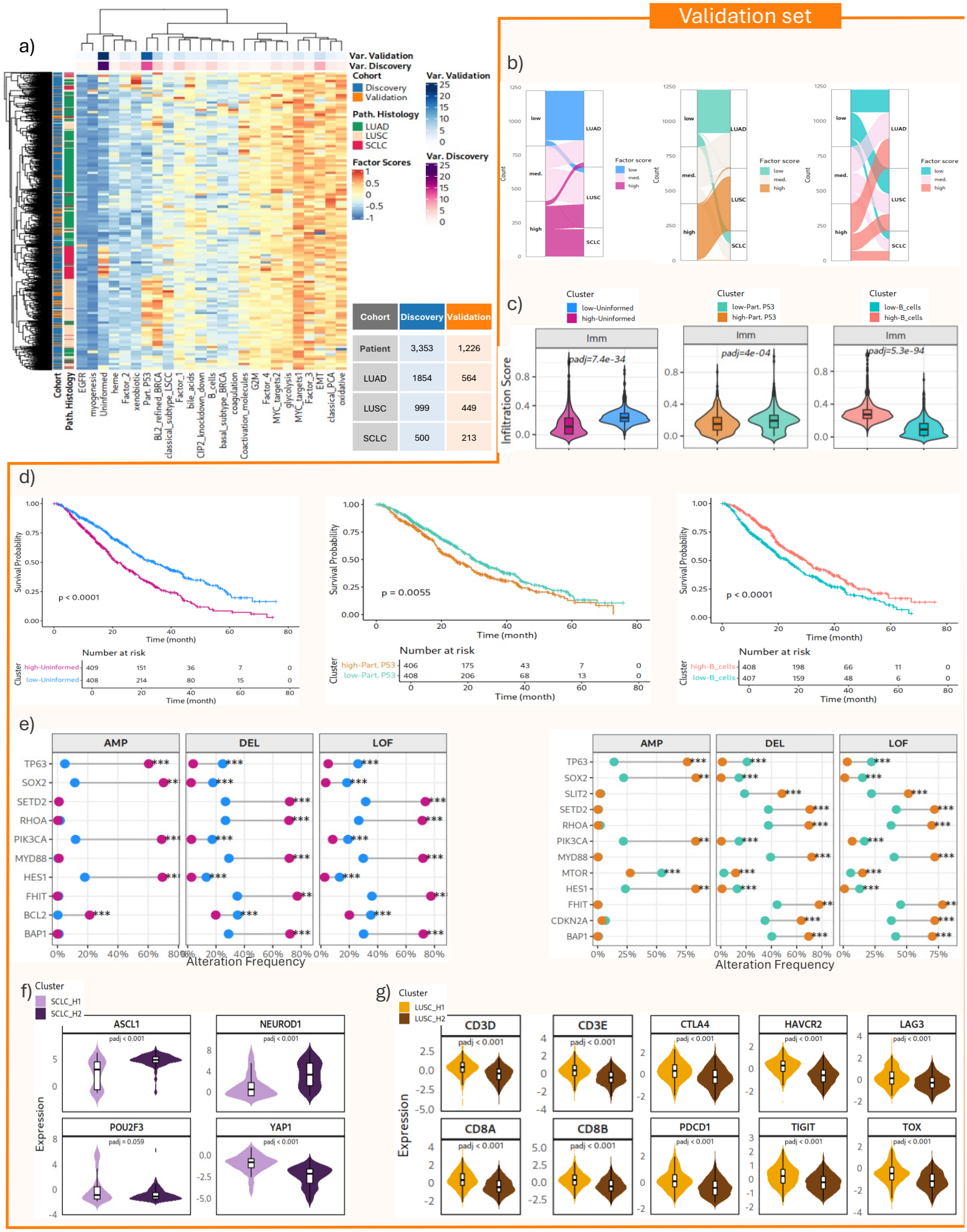
Reproducibility of the molecular programs in the independent cohort. **a**, Heatmap of factor scores across the 25 retained factors for the pooled discovery and validation cohorts (rows, patients; columns, factors), annotated by cohort, by histology, and by each factor’s explained variance in each cohort. Rows and columns are ordered by hierarchical clustering. Inset, composition of the two cohorts. **b**, Alluvial plots of factor score groups (low, medium, high) across histologies in the validation cohort, shown for the *Uninformed, Part. P53*, and *B_cells* factors. **c**, Overall immune score in the high- and low-score clusters of each factor in the validation cohort. **d**, Kaplan–Meier overall survival curves for the high- and low-score clusters of each factor in the validation cohort, with number-at-risk tables. **e**, Alteration frequencies of the top-weighted genes of the *Uninformed* (left) and *Part. P53* (right) factors in their high- and low-score clusters, shown separately for amplification, deletion, and loss-of-function. **f**, Expression of four SCLC lineage-defining transcription factors [13] in SCLC_H1 and SCLC_H2. **g**, Expression of T-cell identity markers (*CD3D, CD3E, CD8A, CD8B*) and canonical T-cell exhaustion markers (*CTLA4, HAVCR2, LAG3, PDCD1, TIGIT, TOX*) in LUSC_H1 and LUSC_H2. ns, not significant; *, *p <* 0.05; **, *p <* 0.01; ***, *p <* 0.001.

Grouping patients by *Uninformed, Part. P53*, and *B_cells* score in the independent cohort reproduced the discovery-cohort histology distributions (Fig. 6b). Nearly all SCLC patients (202 of 213, 94.8%) fell in the Uninformed high-score cluster, the Part. P53 high-score cluster held the large majority of LUSC patients (393 of 449, 87.5%), and the B cells clusters contained substantial numbers of all three histologies (high-score cluster, 216 of 564 LUAD, 123 of 449 LUSC, and 70 of 213 SCLC).

The three focal factors reproduced their discovery-cohort associations. Overall immune scores differed significantly between high- and low-score patients for each factor, in the same direction as before (Fig. 6c). Survival differed significantly in the same direction, worse in the high-score cluster for *Uninformed* and *Part. P53* and better for *B_cells* (Fig. 6d). Alteration frequencies of the top-weighted genes of *Uninformed* and *Part. P53*, including the nine genes shared between their high-score clusters, were concordant in direction (Fig. 6e).

Within-histology structure was also recovered. Applying the same strategy as in the discovery cohort, we clustered validation-cohort SCLC patients on their *Uninformed* scores and LUSC patients on their *Part. P53* scores, in each case using the projected scores. The SCLC transcription-factor axis (*ASCL1, NEUROD1, YAP1*; Fig. 6f) and the pathway and gene-alteration differences between SCLC_H1 and SCLC_H2 matched the discovery cohort (Supplementary Fig. S8a). Within LUSC, the classical and secretory subgroups differed in pathway enrichment (Supplementary Fig. S8b), and both the T-cell identity markers (*CD3D, CD3E, CD8A, CD8B*) and the exhaustion markers (*CTLA4, HAVCR2, LAG3, PDCD1, TIGIT, TOX*) remained elevated in the secretory-like LUSC_H1 subgroup (Fig. 6g).

Taken together, the histology associations, survival differences, immune profiles, genomic patterns, and within-histology structure of the three focal factors were consistent in the independent cohort, supporting the reproducibility of the molecular programs identified in the discovery cohort.

### 2.6 Consensus clustering defines global patient subgroups linked to molecular programs and outcome

Finally, to characterize the global structure of patient heterogeneity in the discovery cohort, we applied consensus clustering to the 25 high-variance MOGI factors (Section 4.3). Stability metrics (Supplementary Fig. S9a, b) supported *k* = 8 as a biologically motivated solution within the stable range. The eight clusters, designated LUAD1_m, LUAD2_m, LUAD3_m, LUAD4_m, LUSC_m, SCLC_m, DETOX_m, and STROMAL_m, were named for either the dominant histology or the dominant biological signal in each (Fig. 7a). LUSC_m and SCLC_m corresponded closely to their histologies, consistent with the histology-associated factors (*Part. P53, Uninformed*) described above (Fig. 7b, c). The *B_cells* factor, by contrast, was not concentrated in any single cluster (Supplementary Fig. S9), consistent with its distribution across histologies, since the consensus clusters largely follow histology.

**Fig 7:**
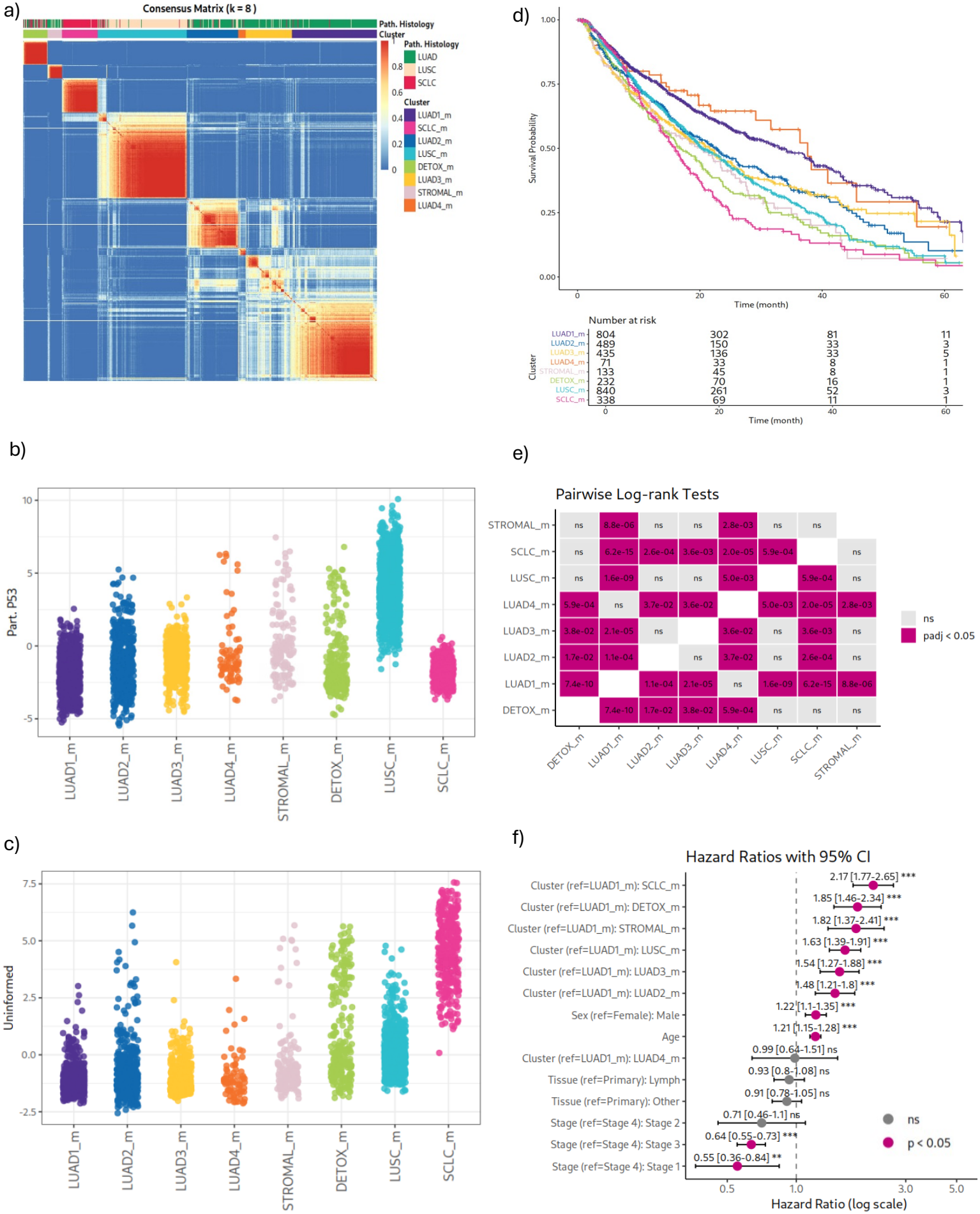
Consensus clustering of MOGI factor scores identifies eight clinically distinct patient subgroups. **a**, Consensus matrix at *k* = 8; each cell gives the frequency with which a pair of patients was assigned to the same cluster across resampling iterations, with annotation tracks for histology and cluster assignment. Clusters are designated with the suffix “_m” to indicate derivation from the MOGI factor space. **b**, *Part. P53* factor scores across the eight clusters. **c**, *Uninformed* factor scores across the eight clusters. **d**, Kaplan–Meier overall survival curves for the eight clusters, with number-at-risk table. **e**, Pairwise log-rank tests between all cluster pairs; color indicates significance after adjustment for multiple comparisons. **f**, Forest plot of hazard ratios with 95% confidence intervals from a multivariable Cox proportional hazards model adjusted for age, sex, stage, and tissue source, with LUAD1_m as the reference cluster. ns, not significant; *, *p <* 0.05; **, *p <* 0.01; ***, *p <* 0.001

Survival differed significantly across the clusters (Fig. 7d, e). In a multivariable Cox model adjusted for stage, age, sex, and tissue source, SCLC_m carried the highest hazard relative to the largest and most favorable cluster, LUAD1_m (HR = 2.17, *p <* 0.001), followed by DETOX_m, STROMAL_m, LUSC_m, and two of the four LUAD subgroups (Fig. 7f). DETOX_m and STROMAL_m were enriched for non-primary tissue samples and driven mainly by sample origin rather than tumor-intrinsic biology. Per-cluster biology, including the LUAD subgroup discriminators and associations with clinical and treatment variables, is detailed in Supplementary Section A.1.

## 3 Discussion

In this study, joint multi-omics analysis of a large real-world cohort of patients with LUAD, LUSC, and SCLC revealed molecular programs that operate both across and within conventional histological boundaries. A neuroendocrine-high, proliferative, immune-cold program encompassed nearly all SCLC but extended into subsets of LUSC and LUAD and was associated with shorter survival. A squamous-lineage program concentrated in LUSC was transcriptionally distinct from the neuroendocrine-high program, yet the two shared nine recurrently altered genes.

A TLS-like immune program, seeded with a B-cell signature but incorporating lymphoid-organizing and T-cell signaling genes beyond it, was associated with longer survival across all three histologies. This is consistent with the mixed B-cell and T-cell composition of tertiary lymphoid structures [40, 41] and resembles reported TLS expression signatures, which likewise combine B-cell and T-cell signaling genes [39]. Bulk co-expression cannot, however, distinguish organized lymphoid aggregates from B and T cells that co-infiltrate the tumor without spatial organization. The program is therefore described as TLS-like, and spatial or histological assessment would be needed to establish whether organized lymphoid structures are present.

At the same time, the joint molecular space separated neuroendocrine-high from neuroendocrine-low SCLC and distinguished molecularly different LUSC groups. Together, these results show that cross-histology molecular programs coexist with substantial within-histology heterogeneity and suggest that histological identity and molecular state are related but not interchangeable dimensions of lung cancer biology.

These programs illustrate how molecular state can provide information beyond histology.

Histology remains a major determinant of lung cancer diagnosis and treatment, so programs that cross histological boundaries capture biological variation not represented by histological classification alone. Patients whose tumors carry a program more characteristic of another histology are not identified by histological diagnosis, and the TLS-like program marks a favorable immune context present in all three histologies. Whether these molecular similarities correspond to similar responses to therapy cannot be determined from the present data, since treatment was assigned in routine care rather than at random and our analyses evaluated prognostic rather than predictive associations. These observations are therefore hypothesis-generating and define specific cross-histology subgroups for prospective, treatment-annotated study.

Several aspects of these findings are, to our knowledge, new. Studies placing SCLC and NSCLC within a single molecular framework remain rare, and previous cross-histology integration in lung cancer has been restricted to the NSCLC histologies [17]. Analyzing the three histologies jointly made it possible to observe that the neuroendocrine-high program is not confined to SCLC, and that the neuroendocrine-high and squamous-lineage programs, although transcriptionally distinct, share nine recurrently altered genes, an overlap that joint analysis allowed to be evaluated directly within a common molecular framework. The TLS-like program likewise emerged as a prognostic axis common to LUAD, LUSC, and SCLC rather than as a feature of any one histology.

A further strength of this study is the scale and clinical depth of the real-world data. The discovery cohort included 3,353 patients with genomic and transcriptomic tumor profiles linked to clinical, treatment, and survival information, followed by independent evaluation in 1,226 additional patients, for 4,579 patients overall. The independent cohort was evaluated without refitting the model, since programs learned in the discovery cohort were kept fixed and independent patients were projected onto them. The availability of real-world treatment information further allowed the principal prognostic associations to be evaluated while accounting for therapies received in routine clinical practice. For all three programs, the survival associations persisted after adjustment for recorded treatment class in the treatment-annotated subset and were also observed within major treatment groups. These analyses support prognostic rather than predictive associations and should not be interpreted as evidence of differential benefit or resistance to specific therapies.

Several limitations should be considered. The study was retrospective and observational, and residual confounding cannot be excluded. Treatment exposure reflects clinical selection rather than random assignment, precluding conclusions about treatment effects. The study is also based entirely on bulk molecular profiles, which represent an average across all cells in a sample. Bulk data cannot resolve which cell populations carry a program, how those cells are arranged in the tissue, or how they interact, so the inferred programs describe composition and state at the sample level only. This applies most directly to the TLS-like program, since confirmation of tertiary lymphoid structures requires information about the spatial organization of immune cells that bulk profiling cannot provide. Similarly, elevated T-cell and exhaustion-associated gene expression in LUSC cannot establish that these markers originate from the same cells or demonstrate functional T-cell exhaustion. Single-cell and spatially resolved profiling, together with analyses of cell-cell interaction, would add layers of information that the present design cannot access. Although the independent cohort contained no overlapping patients and was evaluated without model refitting, both cohorts originated from the same data source and processing framework, so validation across independent institutions and profiling platforms will be important. Finally, the factors represent continuous molecular variation, whereas categorical groupings used in some downstream analyses simplify this underlying continuum.

Overall, these findings support molecular stratification as a complement to histological classification. Clinically relevant molecular states can extend across LUAD, LUSC, and SCLC while preserving meaningful heterogeneity within each histology. Prospective and cross-platform validation will be needed to determine whether these programs can ultimately contribute not only to prognostic stratification but also to treatment selection.

## 4 Methods

### 4.1 Data acquisition and processing

#### 4.1.1 Real-world data definition

This study utilized de-identified real-world data (RWD) from the Tempus [49] multimodal database, comprising comprehensive genomic profiling and longitudinal clinical data collected from routine oncology care settings across multiple institutions in the US.

#### 4.1.2 Cohort size and inclusion/exclusion criteria

Patients were included if they had: (1) solid tumor diagnosis confirmed by pathology review, (2) successful molecular profiling via Tempus xT and RS assays, (3) minimum tumor content 20%, and (4) available clinical metadata. Specimens with inadequate tissue quality, failed quality control metrics, or acid decalcification treatment were excluded.

#### 4.1.3 Molecular assays

##### DNA sequencing

The Tempus xT panel (versions 1–4) targets genes using hybrid-capture next-generation sequencing. Libraries were prepared from formalin-fixed paraffin-embedded (FFPE) tissue using a minimum input of 50 ng DNA and sequenced on Illumina HiSeq 4000 or NovaSeq 6000 platforms to achieve a mean coverage exceeding 500⨯ for tumor samples and 250⨯ for matched normal samples.

##### RNA sequencing

The Tempus RS assay utilized the IDT xGen Exome Research Panel v1.0, comprising 429,826 probes spanning 39 Mb and targeting 19,396 genes, for capture-based RNA sequencing. The RS.v2 assay employed the IDT xGen v2 probe set supplemented with spike-in probes targeting fusion breakpoints and oncogenic viruses.

Libraries were prepared from FFPE tissue using a minimum input of 50 ng total RNA and strand-specific protocols, and were sequenced to approximately 50 million reads per sample (post-deduplication for RS.v2).

#### 4.1.4 RNA-seq preprocessing and normalization

Demultiplexed FASTQ files were aligned to Ensembl GRCh37 Release 75 using STAR aligner (two-pass mode) [50]. BAM files were processed with Opossum [51] to remove unmapped reads and adjust quality scores. RS.v2 reads underwent UMI-based deduplication using UMI-tools [52] prior to quantification. Transcript-level quantification was performed using Kallisto v0.44.0 [53] with pseudo-alignment to 180,253 Ensembl transcripts. Gene-level expression was calculated by summing transcript abundances for 20,061 genes with protein-coding annotations, generating transcripts per million (TPM) values. Expression values were log2-transformed as log2(TPM+1). For cohorts combining RS and RS.v2 data, gene-level batch correction was applied by Tempus using per-gene linear transformations derived from 450 paired samples to harmonize expression distributions.

#### 4.1.5 Copy number variation and single-nucleotide variant calling pipelines

##### SNV/Indel Calling

FASTQ files were aligned to hg19 using Novoalign [54]. Variants were called using Freebayes (ploidy=3) [55] and Pindel [56]. Tumor-only samples employed Bayesian classification (informed by dbSNP [57], gnomAD [58], COSMIC [59]) to distinguish germline from somatic variants. Filter-passing variants required: minimum 3 supporting reads, ≥35x coverage, ≥1% allele fraction for somatic variants, mapping quality ≥30, and base quality ≥20.

##### CNV calling

The Tempus CONA algorithm estimated copy number using circular binary segmentation [60] with integrated log-ratio and B-allele frequency analysis. Coverage was normalized against process-matched normal pools with GC-correction and principal component noise reduction. Tumor purity and ploidy were estimated via grid-search optimization. High-confidence CNV calls required tumor purity ≥30% (≥40% for losses in xT.v4/xE.v2), with *gains ≥*8 copies and homozygous deletions (0 copies) considered validated calls.

##### Fusion detection

DNA fusions were identified using SpeedSeq pipeline [61] with BWA alignment [62], samblaster read separation [63], and Lumpy structural variant calling [64]. Fusions required ≥50 total supporting reads (≥2 discordant pairs, ≥30 split reads). RNA fusions were detected using an ensemble method combining STAR-Fusion v1.9.0 [65] and Mojo v0.0.5, followed by AGFusion annotation [66].

#### 4.1.6 Clinical and sample metadata curation

Clinical data were abstracted from structured and unstructured electronic health records using natural language processing and manual curation. Metadata included: demographics, cancer diagnosis and stage, treatment history, biomarker results, progression events, and survival outcomes. Sample metadata encompassed: specimen type, collection date, tumor content percentage (assessed by board-certified pathologists on H&E-stained slides), and sequencing quality metrics.

#### 4.1.7 Immune deconvolution

Relative proportions of 22 immune cell subtypes were estimated using support vector regression (SVR) with L2 regularization and epsilon-insensitive loss function, implemented via scikit-learn’s nuSVR [67]. This deconvolution approach follows the CIBERSORT method [68], using the LM22 leukocyte gene signature matrix as reference, trained on normalized gene expression profiles from RNA-seq data. Because these values are inferred from bulk expression, they represent relative abundance estimates (referred to as immune scores) rather than direct measurements of cell infiltration or spatial organization, and are interpreted as such throughout.

### 4.2 MOGI algorithm

We developed MOGI, an informed probabilistic multi-omics latent factor framework, to identify latent molecular programs across heterogeneous molecular datasets. MOGI decomposes the observed data from multiple modalities into a shared latent factor matrix *Z* across all samples, while learning modality-specific weight matrices *W* ^(*v*)^ that describe the contribution of each feature in modality *v* to the latent factors. Formally, let 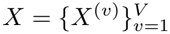denote a collection of data matrices measured on a common set of *N* samples, where each modality *X*^(*v*)^ is represented by an *N × D*^(*v*)^ matrix containing *D*^(*v*)^ features. The latent factor matrix *Z ∈* R^*N ⨯K*^ captures the low-dimensional representation of the samples, while the loading matrix 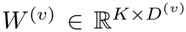quantifies the contribution of features in modality *v* to each latent factor. For each modality *v*,

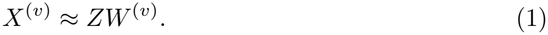

This formulation enables MOGI to capture coordinated sources of variation shared across multiple omics layers while simultaneously preserving modality-specific molecular signals (Fig. 1 MOGI-box).

#### Probabilistic model and spike-and-slab prior

MOGI casts this factorization in a fully probabilistic framework. Each observed entry is modelled as a noisy realisation of the low-rank reconstruction,

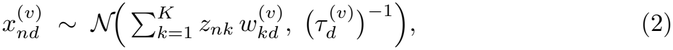

where 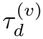 is the feature-wise noise precision with a conjugate prior 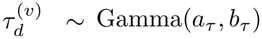. To obtain sparse and interpretable factors, each loading is assigned a spike-and-slab prior [69] through a binary inclusion indicator 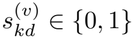

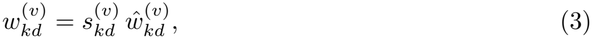

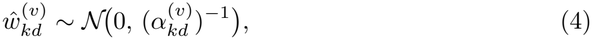

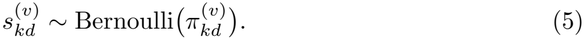

The indicator 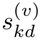 acts as a switch: when 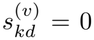(spike) the loading is set exactly to zero, excluding feature *d* from factor *k*; when 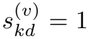 (slab) the loading follows a zero-mean Gaussian whose precision 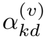 is controlled by an element-wise shrinkage prior, with a separate precision 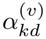 for each feature and factor, 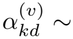 Gamma(*a*_0_, *b*_0_), so that features not supported by the data are shrunk towards zero. The inclusion probability 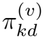 governs how likely feature *d* is to be active in factor *k* and is itself treated as a latent variable, endowed with a conjugate Beta prior,

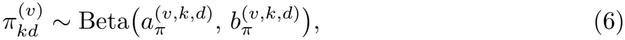

and estimated during inference. The hyperparameters 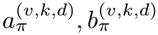of this Beta prior are the mechanism through which biological prior knowledge is incorporated, as described next.

#### Informed prior from gene set annotations

Biological prior knowledge enters MOGI by setting the hyperparameters of the Beta prior in Eq. (6) according to gene set annotations. Each latent factor *k* is associated with a gene set, and the prior on the corresponding inclusion probabilities is chosen as

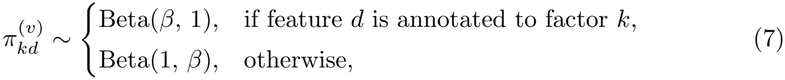

where *β≥* 1 is a global hyperparameter controlling the strength of the gene-set guidance: larger *β* enforces closer agreement between a factor and its annotated gene set, whereas *β* = 1 recovers the uninformative prior. In addition to the gene-set-informed factors, a small number of *uninformed* factors (*n*_uninformed_) are included with an uninformative prior, Beta(1, 1), to capture variation not explained by any gene set. Because the annotation is encoded as a soft prior rather than a hard constraint, the inclusion probabilities remain learnable and can be overwritten by the data when the evidence strongly contradicts the annotation. Specifically, annotated and non-annotated features are initialised with inclusion probabilities 1−fpr and fnr, respectively, where fpr (false-positive rate) and fnr (false-negative rate) quantify the trust placed in the annotation (default fpr = fnr = 0.01). This guides the factorization such that features belonging to the same gene set contribute jointly to a latent factor, yielding biologically meaningful and interpretable programs. The choice of *β* and *n*_uninformed_ is described in Section 4.3.

#### Inference via Gibbs sampling

Posterior inference in MOGI is performed with a Gibbs sampler, which iteratively draws each parameter from its full conditional distribution given the current values of all others. The conjugate prior choices render all full conditionals available in closed form. Each iteration updates, in turn: (i) the loadings *W* ^(*v*)^ and their inclusion indicators 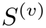, where the slab weights are drawn from a Gaussian full conditional and each indicator 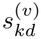 from a Bernoulli full conditional combining the marginal slab likelihood with the inclusion probability 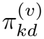 (ii) the shared latent factors *Z*, drawn from their Gaussian full conditional given the loadings and noise precisions; (iii) the shrinkage precisions 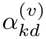 and the inclusion probabilities 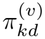 drawn from their Gamma and Beta full conditionals, respectively; and (iv) the noise precisions 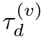 drawn from their Gamma full conditional based on the current reconstruction residuals. The sampler is run for a total of *T* iterations, of which the first *T*_*b*_ are discarded as burn-in.

After burn-in, samples are retained at fixed intervals to form the posterior sample set, and point estimates of *Z* and *W* ^(*v*)^ are obtained as posterior means over the retained samples. Missing values are handled natively by restricting all sufficient statistics to observed entries and are reconstructed from the posterior of the low-rank product *ZW* ^(*v*)^. Convergence is monitored using a Geweke-type diagnostic comparing early and late posterior samples.

#### Latent space projection for new data

The independent cohort was processed identically to the discovery cohort, using the same genes, the same normalization, and the same modality construction, including derivation of the LOF matrix from SNV and CNV deletion calls. Because *W* and the noise precisions were held fixed and no parameters, priors, or hyperparameters were re-estimated, the independent cohort contributed no information to the model and received only factor scores, providing an out-of-sample test.

#### Relationship to existing methods

Conceptually, MOGI is related to multi-view factor analysis methods such as MOFA [69] and MuVI [70], which likewise learn a shared latent space across modalities and, in the case of MuVI, integrate domain knowledge to improve interpretability. MOGI shares with MOFA the same generative factorization and the same spike-and-slab sparsity on the loadings; the key distinction is that MOFA places an *uninformative* prior on the inclusion probabilities (a single value learned per view and factor), whereas MOGI places an *informed* prior driven by gene set annotations, so that each factor is anchored to a known biological program. MOGI further differs from MuVI in two respects. First, the two methods adopt different sparsity priors: MuVI employs a (modified) horseshoe prior, a continuous shrinkage prior, whereas MOGI uses a discrete spike-and-slab prior with an explicit binary inclusion indicator. Second, the inference schemes differ: MuVI relies on gradient-based variational inference, whereas MOGI performs fully Bayesian inference via Gibbs sampling, additionally yielding posterior samples for uncertainty quantification. Together with a native R implementation, these choices distinguish MOGI from existing approaches:

1. **Informed spike-and-slab sparsity**, combining exact feature exclusion with soft, annotation-driven guidance of the latent factors.
2. **Fully Bayesian inference using Gibbs sampling**, enabling flexible estimation of latent factors and weights, integration of prior knowledge, and quantification of uncertainty.
3. **Native R implementation**, facilitating seamless integration with standard bioinformatics workflows.

Through this framework, MOGI provides a robust and interpretable approach for integrating gene expression and gene alteration data, enabling the discovery of latent molecular programs and patient subgroups in complex cancer datasets.

#### R package interface

MOGI is implemented as a native R package to support R-based analytical environments, in contrast to MuVI, which is primarily implemented in Python. The package requires two main inputs:

1. **Gene sets**, provided in a single GMT file, which guide the factorization and improve interpretability of latent factors.
2. **Multi-omics data**, provided as a list of matrices, each corresponding to a molecular modality, with paired samples across modalities.

The output of MOGI is a MOFA-compatible object, in which latent factors are informed by gene sets rather than being purely generic. This compatibility enables the use of existing MOFA functions for downstream analyses, including factor visualization and variance decomposition, while retaining the biological interpretability provided by the gene-set guidance.

### 4.3 MOGI input data and hyperparameter tuning

The Tempus data comprised four molecular modalities: gene expression, copy number amplification (CNV gain), copy number deletion (CNV loss), and single nucleotide variants (SNVs). From these, we derived a gene-level loss-of-function (LOF) representation by combining SNV calls with CNV deletion calls, yielding a unified matrix of potential gene inactivation events. The final modalities supplied to MOGI were gene expression, CNV amplification, CNV deletion, and LOF; SNVs entered the model only through the derived LOF matrix rather than as a separate modality. Each modality was represented as a separate data matrix and jointly modeled within the multi-view framework, and the model internally performs normalization prior to factorization.

Two model-level hyperparameters require selection: the strength of the gene-set guidance *β* (Section 4.2) and the number of uninformed factors *n*_uninformed_. These parameters jointly control the trade-off between reconstruction of the observed data and faithfulness to the supplied prior knowledge. During training, some informed factors may become *overwritten*, meaning that the learned factor deviates substantially from its corresponding gene set and is instead driven primarily by the observed data.

While this flexibility allows the model to capture data-driven signals, excessive overwriting reduces the interpretability of the informed factors. To operationally identify overwritten factors, we applied the gene set enrichment procedure implemented in MOFA (`run_enrichment`), which uses parametric competitive gene set enrichment analysis (PCGSE [71]) to test each factor’s loading vector against the input gene sets. A factor was considered *non-overwritten* if its own initializing gene set appeared among the significantly enriched pathways for that factor, indicating that the fitted loadings retained the prior biological program. Conversely, a factor was considered *overwritten* if its initializing gene set did not appear among the enriched pathways, indicating that the loadings had drifted away from the supplied prior and been redirected toward a data-driven program. In the presentation of results (Fig. 2), non-overwritten factors are labelled by the name of their initializing gene set (e.g., *B_cells, EMT*), whereas overwritten factors are renamed *Factor_1, Factor_2*, …, and the single uninformed factor is labelled *Uninformed*. Factors whose initializing gene set was only partially recovered, appearing among the enriched pathways but not as the top-ranked hit, were prefixed with *Part*. (e.g., *Part. P53*) to indicate partial retention of the prior.

Increasing *n*_uninformed_ shifts variance away from the informed factors and, correspondingly, reduces the number of informed factors that survive the downstream variance filter. To identify appropriate settings, we performed a Pareto front analysis over *n*_uninformed_ ∈ {1, 2, 3} and *β∈* {1, 10, 20, 40, 60, 80, 100, 200}. For each combination, we quantified faithfulness to prior knowledge by counting non-overwritten informed factors and reconstruction performance by the variance explained by the informed factors. Dominant configurations achieving favorable trade-offs between these objectives are shown as the Pareto front (Supplementary Fig. S12). Based on this analysis, we selected *β* = 100 and *n*_uninformed_ = 1. Following model fitting, latent factors were evaluated according to the proportion of their explained variance attributable to the expression modality, for two reasons. First, gene set priors directly inform the expression weights, making the expression modality the primary target of the informed factorization. Second, the expression modality comprises over 5,600 genes compared with 109 genes in the genomic alteration views, providing a substantially richer basis for assessing explained variance. Factors for which the expression modality accounted for more than 50% of their explained variance were retained; of the 245 factors, 25 met this criterion and defined the latent feature space used for downstream analyses. Beyond model-level hyperparameters, the structure of informed latent factors is further influenced by gene-set-specific filtering during preprocessing. Two parameters control which gene sets enter the analysis: the minimum gene count (the smallest absolute number of genes from a gene set that must be present in the dataset for the gene set to be considered) and the gene fraction (the proportion of gene set members that must be present relative to the total gene set size). We used two gene set collections with contrasting characteristics — the Hallmark collection [26], which comprises broad pathways with typically 100–200 genes each, and the Merck-curated collection, which comprises focused, lung-cancer-relevant signatures of substantially smaller size — and adapted the filtering thresholds to each. For all gene sets, a minimum absolute count of 10 genes was required to be present in the dataset. Beyond this shared minimum, the gene fraction threshold was set to 0.9 for the Hallmark collection and 0.8 for the Merck-curated collection. Hallmark gene sets are broad, typically comprising 100–200 genes each, and all were retained even at a 0.9 threshold, reflecting their high coverage in the dataset. Merck-curated gene sets are considerably smaller, at most 25 genes each, so a small number of missing genes represents a much larger proportional loss of the signature; we therefore used a relaxed threshold of 0.8 for this collection, tolerating minor missingness due to coverage gaps while still requiring near-complete presence of each focused signature. This size-aware filtering prevented small but informative signatures from being diluted by low coverage while allowing broad hallmark programs to be retained at a comparably strict coverage requirement.

### 4.4 Downstream analysis of factor scores

#### 4.4.1 Factor-based stratification and clinical association analysis

To investigate associations between latent factors and clinical variables, patients were stratified into three equal-sized groups based on the distribution of factor scores. For each factor, samples were partitioned at the 1/3 and 2/3 quantiles of the factor score distribution, corresponding to low, medium, and high factor activity. Continuous clinical variables, such as age at diagnosis, were similarly discretized into three groups using quantile-based binning to enable comparable categorical association testing.

Associations between factor-based groups and categorical clinical variables (e.g., metastatic status, stage, sample source) were assessed descriptively from contingency tables. For each factor and each clinical variable, a contingency table of factor score group by clinical category was constructed and expected counts under independence were derived. Score groups were defined within the set of patients analyzed for each clinical variable. No significance testing was performed and no correction for multiple comparisons was applied. Prior to this analysis, clinical categories with fewer than 10 patients were excluded to avoid unreliable estimates from small groups; covariates for which fewer than two categories remained after filtering were dropped from the analysis.

To identify which factor-category combinations deviated most from expectation, we computed adjusted standardized residuals from each contingency table. These residuals approximate a standard normal distribution under independence, and values exceeding 2 in magnitude indicate substantial deviation from expected frequencies. Selection was based on these residuals alone. Combinations with a residual above 2, indicating over-representation of a clinical category within a given factor score group, were retained and visualized in a per-covariate summary plot. Where more than one score group exceeded the threshold for the same factor and category, all such groups are shown, and the symbol size reflects the largest residual among them.

### 4.4.2 Subtype-specific clustering

The MOGI framework enables clustering at multiple levels of biological resolution. Uninformed factors capture major sources of variation present in the data without prior constraints and can therefore reveal broad patterns of patient heterogeneity. Informed factors, in contrast, are guided by prior biological knowledge and represent specific molecular programs. Clustering based on individual latent factors thus allows the identification of patient subgroups associated either with global disease structure or with particular biological mechanisms. Inspection of the global latent factor structure revealed that certain factors were strongly associated with specific lung cancer histological types. In particular, the highest scores of the *Uninformed* factor were most strongly associated with small cell lung cancer (SCLC) samples, although the factor was not restricted to this subtype (Section 2.2). To investigate whether this factor could also reveal heterogeneity within SCLC, hierarchical clustering was performed on the subset of SCLC patients using the *Uninformed* factor scores.

Similarly, the *Part. P53* factor showed strong activity in lung squamous cell carcinoma (LUSC) samples. Therefore, hierarchical clustering was performed on the subset of LUSC patients using *Part. P53* factor scores to explore potential substructure within this subtype.

#### 4.4.3 Selection of top-weighted genes for genomic alteration analysis

To characterize the genomic alterations underlying each factor, we identified the top-weighted genes in the CNV amplification, CNV deletion, and loss-of-function modalities. For each factor and each of these three modalities, we ranked genes by the absolute value of their loading and selected the top five. The union of these three lists yielded at most 15 candidate genes per factor; in practice, the number was smaller because several genes were shared between modalities (e.g., a gene appearing among the top five for both deletion and loss-of-function). The resulting union set — fewer than 15 genes for each of the three factors examined — defined the genes subsequently compared between factor-derived clusters in the alteration frequency plots (Figures 3g, 4e, k, and 5g). Because the LOF representation is derived in part from CNV deletion calls, the top-weighted genes of the deletion and LOF modalities overlap substantially, as expected.

#### 4.4.4 Consensus clustering

To investigate global patient stratification based on the integrated molecular representation, consensus clustering was performed using the ConsensusClusterPlus R package [72]. We adopted consensus clustering because its resampling framework produces stable, reproducible patient groups and offers objective criteria (consensus matrix stability, delta-area, and CDF curves) for selecting the number of clusters. It is also widely used for molecular subtype discovery in cancer, making the resulting clusters directly comparable to established histology- and expression-based classifications. Clustering was conducted on the filtered latent factor space using Spearman correlation as the similarity metric.

Cluster number was selected using the delta area plot and consensus CDF curves (Supplementary Fig. S9a, b). The delta area showed diminishing stability gains beyond k=5–6, and the consensus CDF curves converged from k=8 onward, indicating no further improvement in cluster stability at higher k.

These clusters were subsequently used for downstream analyses, including associations with clinical characteristics, treatment information, and survival outcomes.

Associations between the consensus clusters and categorical clinical and treatment variables were assessed from cluster by variable contingency tables. For each variable, expected cell counts under the null hypothesis of independence were computed. Where all expected counts were at least 5, the asymptotic chi-square test was applied. Where any expected count fell below 5, or where the table was degenerate, Fisher’s exact test was used instead, with p-values obtained by Monte Carlo approximation over *B* = 10,000 replicates, since exact enumeration is computationally prohibitive for tables larger than 2 by 2. P-values were adjusted across the clinical variables tested using the Benjamini–Hochberg procedure. The test applied, the adjusted p-value, and the number of patients included are annotated on each panel (Supplementary Fig. S10 and Fig. S11).

#### 4.4.5 Survival analysis

Survival analyses were performed to evaluate the clinical relevance of latent factors and consensus patient clusters, using the `survival` R package [73]. Overall survival was measured from the date of initial diagnosis to death or last known contact. Kaplan–Meier estimation (`survfit`) was used to visualize survival curves for factor-derived clusters (high vs low-score clusters) and consensus clusters, and differences between groups were assessed using the log-rank test (`survdiff`), with p-values obtained from the chi-square statistic on *g −* 1 degrees of freedom for *g* compared groups. For factor-based analyses, patients were grouped by low, medium, and high factor activity (partitioned at the 1/3 and 2/3 quantiles of the score distribution, as described in Section 4.4.1), and number-at-risk tables are reported alongside each survival curve. Where multiple groups were compared pairwise, as for the consensus clusters, log-rank p-values were adjusted for multiple comparisons using the Benjamini–Hochberg procedure, and both unadjusted and adjusted p-values are reported.

To evaluate whether the prognostic effect of each factor was independent of confounding clinical and biological covariates, multivariable Cox proportional hazards models were fit with the `coxph` function of the `survival` package. In these models, the hazard ratio (HR) for each predictor quantifies its association with the instantaneous risk of death, adjusted for all other covariates, with *HR >* 1 indicating higher risk (poorer survival), *HR <* 1 indicating lower risk (better survival), and *HR* = 1 indicating no association. Continuous factor scores were included as predictors alongside covariates comprising per-cell-type immune scores (B cells, CD4 T cells, CD8 T cells, NK cells, macrophages, and overall immune score), age at diagnosis, sex, disease stage, and tissue source. Histological subtype was included as a covariate only for factors that were not strongly associated with a single subtype (e.g., the *B_cells* factor); for the *Uninformed* and *Part. P53* factors, subtype was deliberately excluded to avoid collinearity with the factor score. To evaluate whether the association between each factor and survival persisted after adjustment for recorded treatment class, an additional Cox model was fit within the subset of patients with available therapy information, with treatment class included as a covariate. Treatment information was available only for stage 4 patients, so these analyses were restricted to that group and stage was uninformative within it. Where multivariable Cox analyses were performed for consensus clusters rather than individual factors, the largest cluster with favorable survival (*LUAD1_m*) was used as the reference category.

Hazard ratios are reported with 95% confidence intervals, in which a confidence interval excluding 1 denotes a statistically significant association; all tests were two-sided, with *p <* 0.05 considered significant. For the *B_cells* factor model, in which the factor score and the estimated B-cell score showed opposing directions of effect, we quantified the shared variance between these two predictors. Their Pearson correlation was moderate (*r≈* 0.5), corresponding to a pairwise variance inflation factor of approximately 1.33, indicating that the opposing directions of effect are unlikely to be explained by collinearity between these two variables alone.

#### 4.4.6 Transcriptional and immune characterization of factor-derived clusters

The gene set enrichment applied to the factor loadings (Section 4.3) describes the program a factor encodes, not the biology that distinguishes patients in whom the program is active from those in whom it is not. For the *Uninformed* factor, which was seeded with no gene set, and for the *Part. P53* factor, whose seeding gene set was retained only partially, this distinction matters, since neither factor’s biology is fully described by its enriched loading pathways. We therefore characterized both factors from a differential expression comparison between their high- and low-score clusters. Differential expression between the high- and low-score clusters was assessed with the limma R package [74]. Normalized expression values were fitted with a linear model contrasting the two clusters, and moderated *t* statistics were obtained by empirical Bayes shrinkage of the residual variances. Genes were ranked by the moderated *t* statistic to give a signed ranking of the transcriptional difference between clusters.

The ranked gene list was then tested for gene set enrichment with the `fgsea` R package [75], using the same collection of cancer hallmark and lung-cancer-associated gene sets supplied as priors to the model (Supplementary Table 1). Enrichment p-values were adjusted for multiple comparisons using the Benjamini–Hochberg procedure, and pathways with an adjusted p-value below 0.05 were considered significantly enriched. In the enrichment plots, pathways are ordered by −log_10_(padj) and colored by the cluster in which they are up-regulated, determined by the sign of the normalized enrichment score. The same procedure was applied to the within-histology comparisons and to the comparisons between the SCLC and LUSC subgroups.

Immune scores were compared between factor-derived clusters using the two-sided Wilcoxon rank-sum test, chosen because the deconvolution estimates are bounded and not normally distributed. Each of the six immune scores was tested separately, and p-values were adjusted for multiple comparisons using the Benjamini–Hochberg procedure. The same test was applied to the within-histology comparisons, to the comparisons between the SCLC and LUSC subgroups, and, in pairwise form across the eight consensus clusters, to the comparisons shown in Supplementary Fig. S11. Comparisons with an adjusted p-value below 0.05 were considered significant.

## Data availability

The data used in this study were obtained from Tempus under a data use agreement and are not publicly available.

## Code availability

The MOGI R package is available at https://github.com/MLO-lab/MOGI-git/.

