## Appendix for "Pan-lung cancer analysis using guided multi-omics factor analysis reveals cross-histology and within histology heterogeneity"

### Appendix A

#### A.1 Additional characterization of consensus-derived patient subgroups

Consensus clustering of the 25 high-variance MOGI factors identified a stable range of patient partitions (Methods). Selection of the final cluster number was guided by the delta-area and consensus cumulative distribution function (CDF) curves (Supplementary Fig. S9a,b). The incremental gain in consensus stability diminished beyond approximately $k = 5$–$6$, while the CDF curves showed little additional change from $k = 8$ onward. We therefore selected $k = 8$ as a biologically informative solution within the stable range. The resulting eight clusters and their associations with histology and survival are described in the main text (Fig. 7).

Examination of additional factor-score distributions further characterized the molecular differences among these clusters (Supplementary Fig. S9c–f). Among the LUAD-dominated clusters, LUAD2_m was characterized by lower *EMT* factor activity, whereas LUAD4_m showed lower *MYC_targets1* activity. LUAD1_m and LUAD3_m were not distinguished by a single dominant factor, suggesting that their separation reflects combinations of molecular programs rather than one strongly discriminating axis.

The biologically named clusters showed distinct factor profiles. DETOX_m exhibited elevated *Xenobiotic* factor activity, consistent with the detoxification-related signal underlying its designation, whereas STROMAL_m showed elevated *Myogenesis* factor activity (Supplementary Fig. S9e,f). Both clusters were enriched for non-primary tissue samples, indicating that their molecular profiles were strongly associated with sample source and may capture tissue- or microenvironment-related variation in addition to tumor-intrinsic biology. Additional associations of the consensus clusters with clinical and treatment variables are shown in Supplementary Figs. S10 and S11.

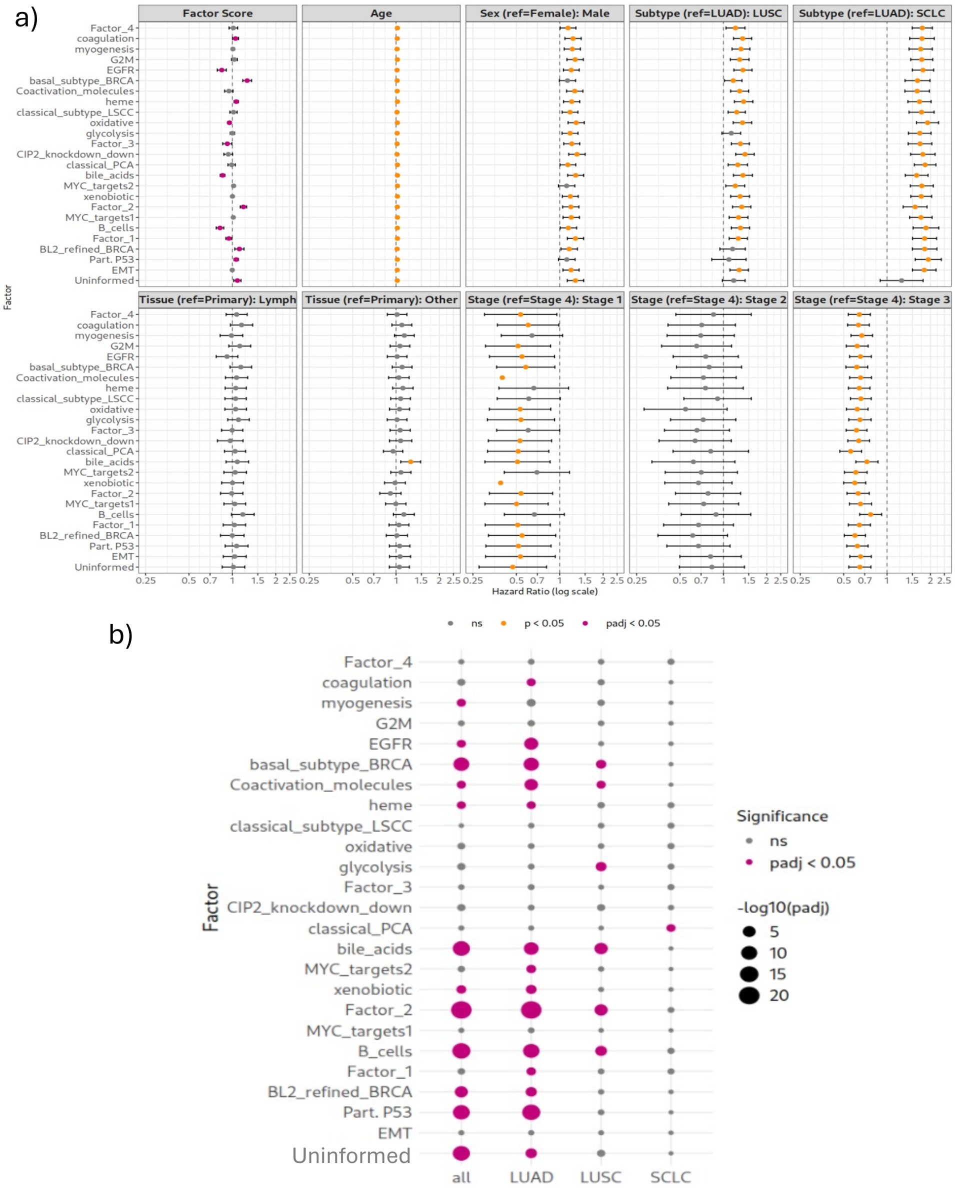



**Fig. S1**: Factor-level survival associations. **a**, Forest plots of hazard ratios from multivariable Cox proportional hazards models fitted for each of the 25 retained factors, showing the factor-score coefficient together with all covariates, comprising age, sex, histology (reference LUAD), tissue source (reference primary), and disease stage (reference stage 4). Points are colored by significance (gray, ns; orange, $p < 0.05$; magenta, padj $< 0.05$). **b**, Log-rank comparison of overall survival between the high- and low-score clusters of each factor, performed in the full cohort and within each histology separately. Patients were divided into score tertiles and the high and low groups compared. Dot size reflects $-\log_{10}(\text{padj})$ and color indicates significance after adjustment for multiple comparisons.

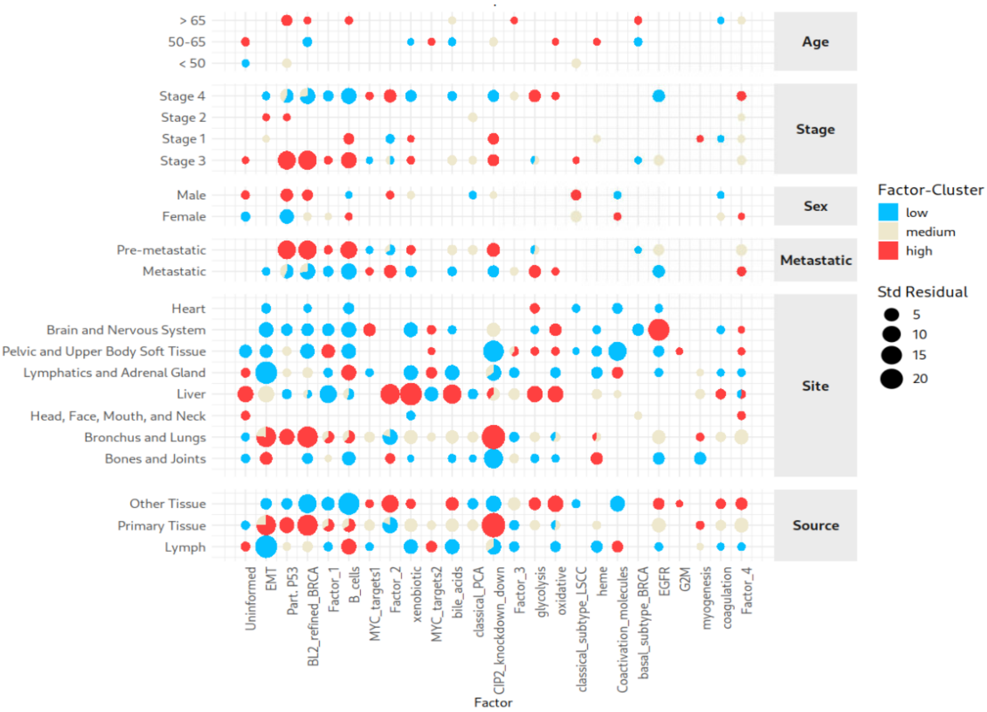



**Fig. S2**: Associations between factor score groups and clinical characteristics. Patients were divided into low, medium, and high score groups for each of the 25 retained factors, and associations with categorical clinical variables were assessed from chi-square contingency tables. Each point marks a factor–category combination that was over-represented relative to expectation under independence, based on a standardized residual greater than 2, with symbol size reflecting the largest residual for that combination and color indicating the score group or groups in which the category was over-represented. Clinical variables comprise age at diagnosis, disease stage, sex, metastatic status, biopsy site, and sample source.

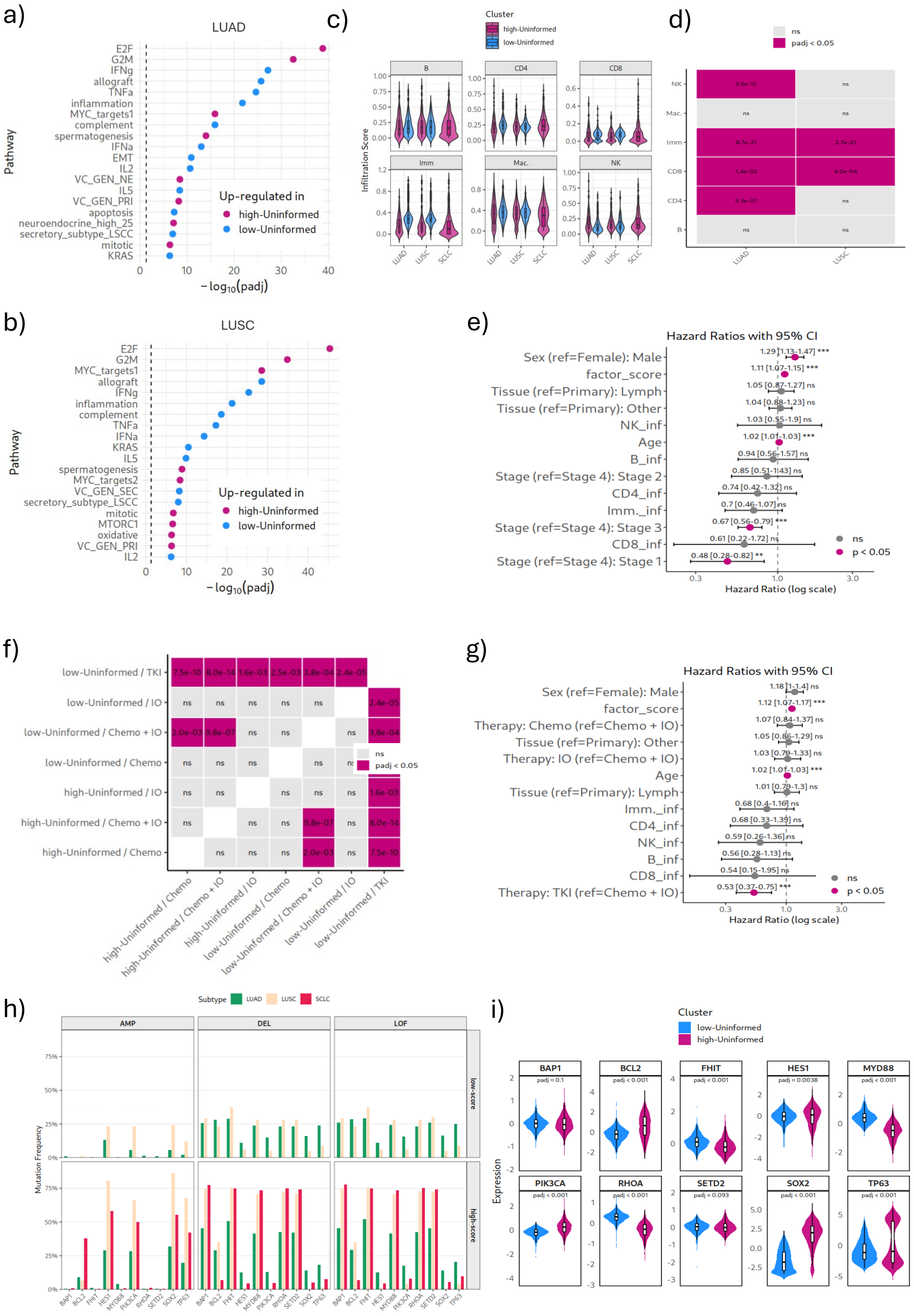

a)
LUAD
Pathway
E2F
G2M
IFNg
allograft
TNFa
inflammation
MYC_targets1
complement
spermatogenesis
IFNa
EMT
IL2
VC_GEN_NE
IL5
VC_GEN_PRI
apoptosis
neuroendocrine_high_25
secretory_subtype_LSCC
mitotic
KRAS
Up-regulated in
high-Uninformed
low-Uninformed
0 10 20 30 40
$-\log_{10}(\text{padj})$
b)
LUSC
Pathway
E2F
G2M
MYC_targets1
allograft
IFNg
inflammation
complement
TNFa
IFNa
KRAS
IL5
spermatogenesis
MYC_targets2
VC_GEN_SEC
secretory_subtype_LSCC
mitotic
MTORC1
oxidative
VC_GEN_PRI
IL2
Up-regulated in
high-Uninformed
low-Uninformed
0 10 20 30 40
$-\log_{10}(\text{padj})$
c)
Cluster
high-Uninformed
low-Uninformed
Infiltration Score
B
1.00 0.75 0.50 0.25 0.00
CD4
1.00 0.75 0.50 0.25 0.00
CD8
0.6 0.4 0.2 0.0
Imm
1.2 0.8 0.4 0.0
Mac.
0.8 0.4 0.0
NK
1.00 0.75 0.50 0.25 0.00
LUAD LUSC SCLC
LUAD LUSC SCLC
LUAD LUSC SCLC
d)
ns
padj < 0.05
NK 9.6e-12 ns
Mac. ns ns
Imm 8.7e-21 2.7e-21
CD8 1.4e-02 4.0e-04
CD4 9.3e-07 ns
B ns ns
LUAD LUSC
e)
Hazard Ratios with 95% CI
Sex (ref=Female): Male 1.29 [1.13-1.47] ***
factor_score 1.11 [1.07-1.15] ***
Tissue (ref=Primary): Lymph 1.05 [0.87-1.27] ns
Tissue (ref=Primary): Other 1.04 [0.88-1.23] ns
NK_inf 1.03 [0.55-1.9] ns
Age 1.02 [1.01-1.03] ***
B_inf 0.94 [0.56-1.57] ns
Stage (ref=Stage 4): Stage 2 0.85 [0.51-1.43] ns
CD4_inf 0.74 [0.42-1.32] ns
Imm._inf 0.7 [0.46-1.07] ns
Stage (ref=Stage 4): Stage 3 0.67 [0.56-0.79] ***
CD8_inf 0.61 [0.22-1.72] ns
Stage (ref=Stage 4): Stage 1 0.48 [0.28-0.82] **
ns
p < 0.05
0.3 1.0 3.0
Hazard Ratio (log scale)
f)
low-Uninformed / TKI 7.5e-10 8.0e-14 1.6e-03 2.5e-03 3.8e-04 2.4e-05
low-Uninformed / IO ns ns ns ns ns 2.4e-05
low-Uninformed / Chemo + IO 2.0e-03 9.8e-07 ns ns ns 3.8e-04
low-Uninformed / Chemo ns ns ns ns ns
high-Uninformed / IO ns ns ns ns ns 1.6e-03
high-Uninformed / Chemo + IO ns ns ns 9.8e-07 ns 8.0e-14
high-Uninformed / Chemo ns ns ns 2.0e-03 ns 7.5e-10
ns
padj < 0.05
high-Uninformed / Chemo
high-Uninformed / Chemo + IO
high-Uninformed / IO
low-Uninformed / Chemo
low-Uninformed / Chemo + IO
low-Uninformed / IO
low-Uninformed / TKI
g)
Hazard Ratios with 95% CI
Sex (ref=Female): Male 1.18 [1-1.4] ns
factor_score 1.12 [1.07-1.17] ***
Therapy: Chemo (ref=Chemo + IO) 1.07 [0.84-1.37] ns
Tissue (ref=Primary): Other 1.05 [0.86-1.29] ns
Therapy: IO (ref=Chemo + IO) 1.03 [0.79-1.33] ns
Age 1.02 [1.01-1.03] ***
Tissue (ref=Primary): Lymph 1.01 [0.79-1.3] ns
Imm._inf 0.68 [0.4-1.16] ns
CD4_inf 0.68 [0.33-1.39] ns
NK_inf 0.59 [0.26-1.36] ns
B_inf 0.56 [0.28-1.13] ns
CD8_inf 0.54 [0.15-1.95] ns
Therapy: TKI (ref=Chemo + IO) 0.53 [0.37-0.75] ***
ns
p < 0.05
0.3 1.0 3.0
Hazard Ratio (log scale)
h)
Subtype LUAD LUSC SCLC
AMP DEL LOF
low-score
high-score
Mutation Frequency
75% 50% 25% 0%
75% 50% 25% 0%
BAP1 BCL2 FHIT HES1 MYD88 PIK3CA RHOA SETD2 SOX2 TP63
BAP1 BCL2 FHIT HES1 MYD88 PIK3CA RHOA SETD2 SOX2 TP63
BAP1 BCL2 FHIT HES1 MYD88 PIK3CA RHOA SETD2 SOX2 TP63
i)
Cluster
low-Uninformed
high-Uninformed
Expression
BAP1
padj = 0.1
2 1 0 -1 -2
BCL2
padj < 0.001
4 2 0 -2
FHIT
padj < 0.001
4 2 0
HES1
padj = 0.0038
2 0 -2 -4
MYD88
padj < 0.001
2 0 -2
PIK3CA
padj < 0.001
2 0 -2 -4
RHOA
padj < 0.001
1 0 -1 -2 -3
SETD2
padj = 0.093
2 1 0 -1 -2 -3
SOX2
padj < 0.001
5.0 2.5 0.0 -2.5
TP63
padj < 0.001
5 0 -5

**Fig. S3**: Additional characterization of the *Uninformed* factor. **a**, **b**, Gene set enrichment analysis of the high- versus low-score expression comparison performed within LUAD (**a**) and within LUSC (**b**) separately. Pathways are ordered by $-\log_{10}(\text{padj})$ and colored by the cluster in which they are up-regulated. **c**, Immune scores from expression-based deconvolution for B cells, CD4 T cells, CD8 T cells, overall immune (Imm), macrophages (Mac.), and NK cells in the high- and low-score clusters, shown separately for LUAD, LUSC, and SCLC. **d**, Significance of the high- versus low-score difference in each immune score within LUAD and within LUSC. Cells are colored by significance (gray, ns; magenta, padj $< 0.05$) and labelled with the adjusted $p$ value. **e**, Forest plot of hazard ratios from a multivariable Cox proportional hazards model of the factor score adjusted for per-cell-type immune score, age, sex, tissue source (reference primary), and disease stage (reference stage 4), with histology excluded to avoid collinearity with the factor score. **f**, Pairwise log-rank comparison of overall survival between groups defined by cluster assignment and treatment class, in the stage 4 subset with recorded therapy. Cells are colored by significance (gray, ns; magenta, padj $< 0.05$) and labelled with the adjusted $p$ value. **g**, Forest plot of hazard ratios from a multivariable Cox proportional hazards model in the same subset, with recorded treatment class (reference chemotherapy plus immunotherapy) included in place of stage. **h**, Alteration frequencies of the top-weighted genes across the amplification (AMP), deletion (DEL), and loss-of-function (LOF) modalities, shown separately for the low-score (top) and high-score (bottom) clusters and colored by histology. **i**, Expression of the top-weighted genes in the high- and low-score clusters, with adjusted $p$ values from between-cluster comparison. In **e** and **g**, points are colored by significance (gray, ns; magenta, $p < 0.05$).

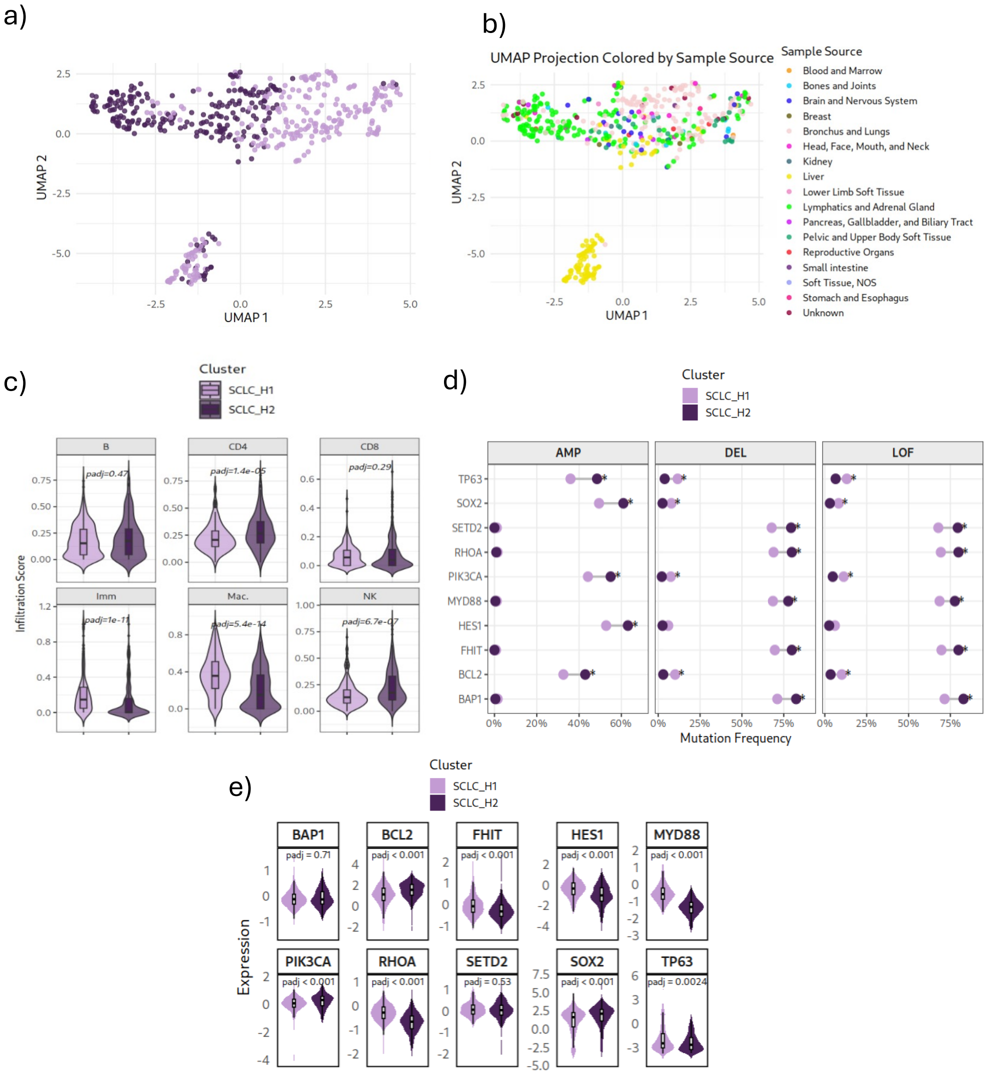



**Fig. S4**: Additional characterization of the SCLC subgroups defined by the *Uninformed* factor. **a**, UMAP projection of the SCLC expression data, colored by subgroup assignment (SCLC_H1, SCLC_H2). **b**, The same projection colored by sample source. **c**, Immune scores from expression-based deconvolution for B cells, CD4 T cells, CD8 T cells, overall immune (Imm), macrophages (Mac.), and NK cells in the two subgroups, with adjusted $p$ values from between-subgroup comparison. **d**, Alteration frequencies of the top-weighted genes in the two subgroups across the amplification (AMP), deletion (DEL), and loss-of-function (LOF) modalities. *, padj $< 0.05$; **, padj $< 0.01$; ***, padj $< 0.001$. **e**, Expression of the top-weighted genes in the two subgroups, with adjusted $p$ values from between-subgroup comparison.

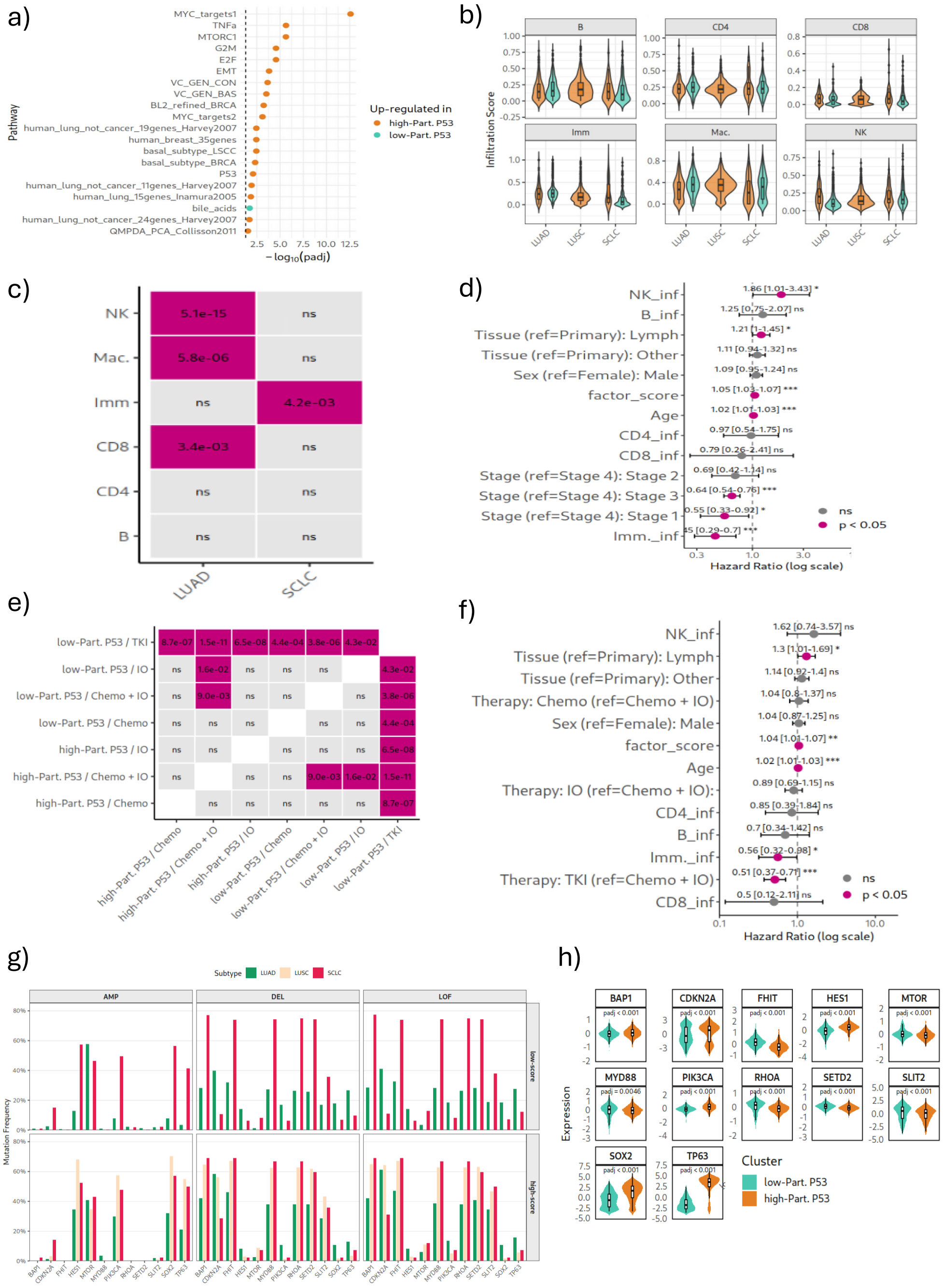

a)
Pathway
MYC_targets1
TNFa
MTORC1
G2M
E2F
EMT
VC_GEN_CON
VC_GEN_BAS
BL2_refined_BRCA
MYC_targets2
human_lung_not_cancer_19genes_Harvey2007
human_breast_35genes
basal_subtype_LSCC
basal_subtype_BRCA
P53
human_lung_not_cancer_11genes_Harvey2007
human_lung_15genes_Inamura2005
bile_acids
human_lung_not_cancer_24genes_Harvey2007
QMPDA_PCA_Collisson2011
2.5 5.0 7.5 10.0 12.5
$-\log_{10}(\text{padj})$
Up-regulated in
high-Part. P53
low-Part. P53
b)
Infiltration Score
B
1.00 0.75 0.50 0.25 0.00 -0.25
CD4
1.00 0.75 0.50 0.25 0.00
CD8
0.8 0.6 0.4 0.2 0.0
Imm
1.0 0.5 0.0
Mac.
0.8 0.4 0.0
NK
0.75 0.50 0.25 0.00
LUAD LUSC SCLC
LUAD LUSC SCLC
LUAD LUSC SCLC
c)
NK 5.1e-15 ns
Mac. 5.8e-06 ns
Imm ns 4.2e-03
CD8 3.4e-03 ns
CD4 ns ns
B ns ns
LUAD SCLC
d)
NK_inf 1.86 [1.01-3.43] *
B_inf 1.25 [0.75-2.07] ns
Tissue (ref=Primary): Lymph 1.21 [1-1.45] *
Tissue (ref=Primary): Other 1.11 [0.94-1.32] ns
Sex (ref=Female): Male 1.09 [0.95-1.24] ns
factor_score 1.05 [1.03-1.07] ***
Age 1.02 [1.01-1.03] ***
CD4_inf 0.97 [0.54-1.75] ns
CD8_inf 0.79 [0.26-2.41] ns
Stage (ref=Stage 4): Stage 2 0.69 [0.42-1.14] ns
Stage (ref=Stage 4): Stage 3 0.64 [0.54-0.76] ***
Stage (ref=Stage 4): Stage 1 0.55 [0.33-0.92] *
Imm._inf 45 [0.29-0.7] ***
0.3 1.0 3.0
Hazard Ratio (log scale)
ns
p < 0.05
e)
low-Part. P53 / TKI 8.7e-07 1.5e-11 6.5e-08 4.4e-04 3.8e-06 4.3e-02
low-Part. P53 / IO ns 1.6e-02 ns ns ns 4.3e-02
low-Part. P53 / Chemo + IO ns 9.0e-03 ns ns ns 3.8e-06
low-Part. P53 / Chemo ns ns ns ns ns 4.4e-04
high-Part. P53 / IO ns ns ns ns ns 6.5e-08
high-Part. P53 / Chemo + IO ns ns ns 9.0e-03 1.6e-02 1.5e-11
high-Part. P53 / Chemo ns ns ns ns ns 8.7e-07
high-Part. P53 / Chemo
high-Part. P53 / Chemo + IO
high-Part. P53 / IO
low-Part. P53 / Chemo
low-Part. P53 / Chemo + IO
low-Part. P53 / IO
low-Part. P53 / TKI
f)
NK_inf 1.62 [0.74-3.57] ns
Tissue (ref=Primary): Lymph 1.3 [1.01-1.69] *
Tissue (ref=Primary): Other 1.14 [0.92-1.4] ns
Therapy: Chemo (ref=Chemo + IO) 1.04 [0.8-1.37] ns
Sex (ref=Female): Male 1.04 [0.87-1.25] ns
factor_score 1.04 [1.01-1.07] **
Age 1.02 [1.01-1.03] ***
Therapy: IO (ref=Chemo + IO): 0.89 [0.69-1.15] ns
CD4_inf 0.85 [0.39-1.84] ns
B_inf 0.7 [0.34-1.42] ns
Imm._inf 0.56 [0.32-0.98] *
Therapy: TKI (ref=Chemo + IO) 0.51 [0.37-0.71] ***
CD8_inf 0.5 [0.12-2.11] ns
0.1 1.0 10.0
Hazard Ratio (log scale)
ns
p < 0.05
g)
Subtype LUAD LUSC SCLC
Mutation Frequency
AMP DEL LOF
low-score
80% 60% 40% 20% 0%
high-score
80% 60% 40% 20% 0%
BAP1 CDKN2A FHIT HES1 MTOR MYD88 PIK3CA RHOA SETD2 SLIT2 SOX2 TP63
BAP1 CDKN2A FHIT HES1 MTOR MYD88 PIK3CA RHOA SETD2 SLIT2 SOX2 TP63
BAP1 CDKN2A FHIT HES1 MTOR MYD88 PIK3CA RHOA SETD2 SLIT2 SOX2 TP63
h)
Expression
BAP1
padj < 0.001
1 0 -1 -2
CDKN2A
padj < 0.001
3 0 -3
FHIT
padj < 0.001
3 2 1 0 -1
HES1
padj < 0.001
2 0 -2 -4
MTOR
padj < 0.001
2 1 0 -1 -2
MYD88
padj = 0.0046
2 1 0 -1 -2 -3
PIK3CA
padj < 0.001
2 0 -2 -4
RHOA
padj < 0.001
1 0 -1 -2
SETD2
padj < 0.001
2 1 0 -1 -2 -3
SLIT2
padj < 0.001
5.0 2.5 0.0 -2.5 -5.0
SOX2
padj < 0.001
7.5 5.0 2.5 0.0 -2.5 -5.0
TP63
padj < 0.001
7.5 5.0 2.5 0.0 -2.5 -5.0
Cluster
low-Part. P53
high-Part. P53

**Fig. S5**: Additional characterization of the *Part. P53* factor. **a**, Gene set enrichment analysis of the high- versus low-score expression comparison. Pathways are ordered by $-\log_{10}(\text{padj})$ and colored by the cluster in which they are up-regulated. **b**, Immune scores from expression-based deconvolution for B cells, CD4 T cells, CD8 T cells, overall immune (Imm), macrophages (Mac.), and NK cells in the high- and low-score clusters, shown separately for LUAD, LUSC, and SCLC. **c**, Significance of the high- versus low-score difference in each immune score within LUAD and within SCLC. Cells are colored by significance (gray, ns; magenta, padj $< 0.05$) and labelled with the adjusted $p$ value. **d**, Forest plot of hazard ratios from a multivariable Cox proportional hazards model of the factor score adjusted for per-cell-type immune score, disease stage (reference stage 4), tissue source (reference primary), age, and sex, with histology excluded to avoid collinearity with the factor score. **e**, Pairwise log-rank comparison of overall survival between groups defined by cluster assignment and treatment class, in the subset with recorded therapy. Cells are colored by significance (gray, ns; magenta, padj $< 0.05$) and labelled with the adjusted $p$ value. **f**, Forest plot of hazard ratios from a multivariable Cox proportional hazards model in the same subset, with recorded treatment class (reference chemotherapy plus immunotherapy) included in place of stage. **g**, Alteration frequencies of the top-weighted genes across the amplification (AMP), deletion (DEL), and loss-of-function (LOF) modalities, shown separately for the low-score (top) and high-score (bottom) clusters and colored by histology. **h**, Expression of the top-weighted genes in the high- and low-score clusters, with adjusted $p$ values from between-cluster comparison. In **d** and **f**, points are colored by significance (gray, ns; magenta, $p < 0.05$).

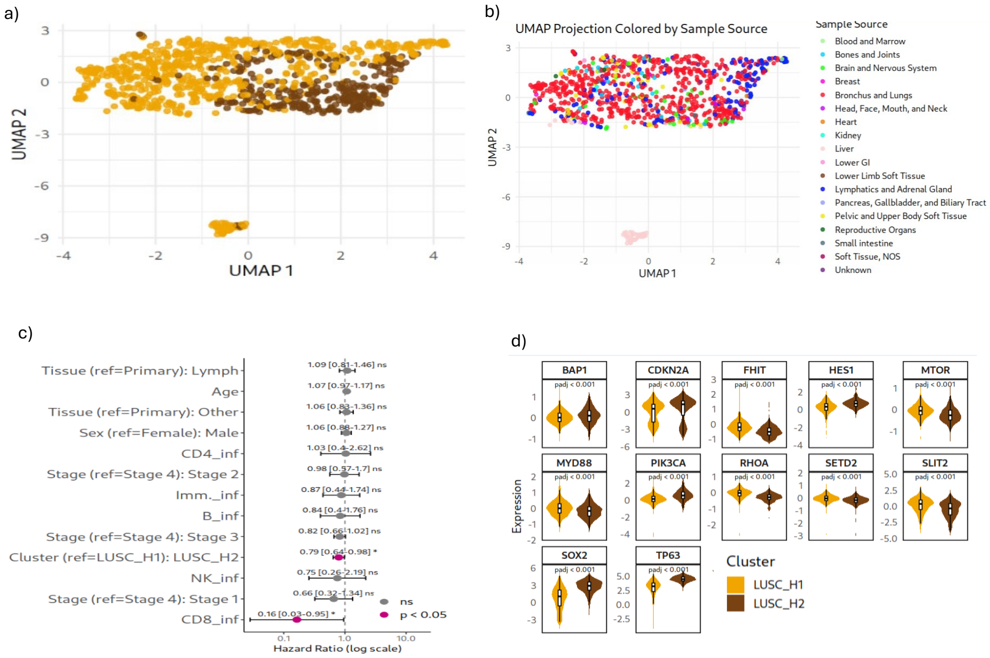



**Fig. S6**: Additional characterization of the LUSC subgroups defined by the *Part. P53* factor. **a**, UMAP projection of the LUSC expression data, colored by subgroup assignment (LUSC_H1, LUSC_H2). **b**, The same projection colored by sample source. **c**, Forest plot of hazard ratios from a multivariable Cox proportional hazards model of subgroup assignment (reference LUSC_H1) adjusted for per-cell-type immune score, disease stage (reference stage 4), tissue source (reference primary), age, and sex. Points are colored by significance (gray, ns; magenta, $p < 0.05$). **d**, Expression of the top-weighted genes in the two subgroups, with adjusted $p$ values from between-subgroup comparison.

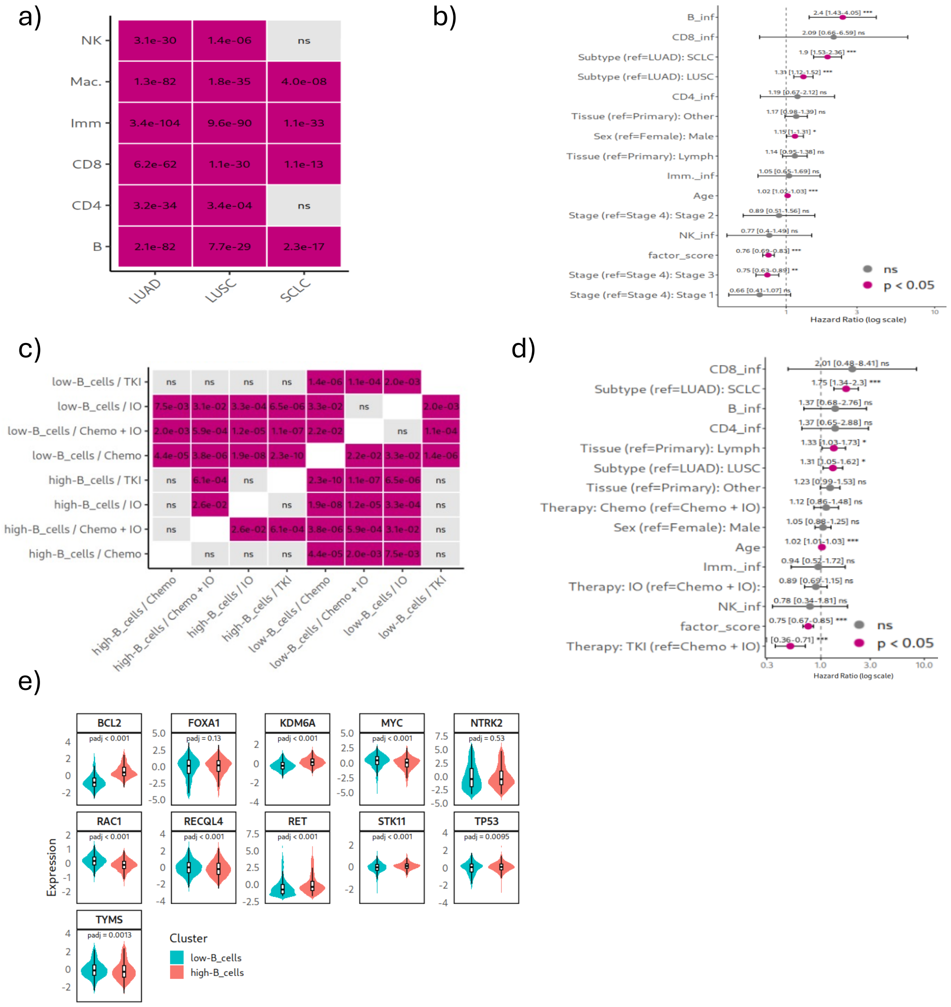


**Fig. S7**: Additional characterization of the *B_cells* factor. **a**, Significance of the high- versus low-score difference in each immune score within LUAD, LUSC, and SCLC. Cells are colored by significance (gray, ns; magenta, padj $< 0.05$) and labelled with the adjusted $p$ value. **b**, Forest plot of hazard ratios from a multivariable Cox proportional hazards model of the factor score adjusted for per-cell-type immune score, histology (reference LUAD), disease stage (reference stage 4), tissue source (reference primary), age, and sex. **c**, Pairwise log-rank comparison of overall survival between groups defined by cluster assignment and treatment class, in the subset with recorded therapy. Cells are colored by significance (gray, ns; magenta, padj $< 0.05$) and labelled with the adjusted $p$ value. **d**, Forest plot of hazard ratios from a multivariable Cox proportional hazards model in the same subset, with recorded treatment class (reference chemotherapy plus immunotherapy) included in place of stage. **e**, Expression of the top-weighted genes in the high- and low-score clusters, with adjusted $p$ values from between-cluster comparison. In **b** and **d**, points are colored by significance (gray, ns; magenta, $p < 0.05$).

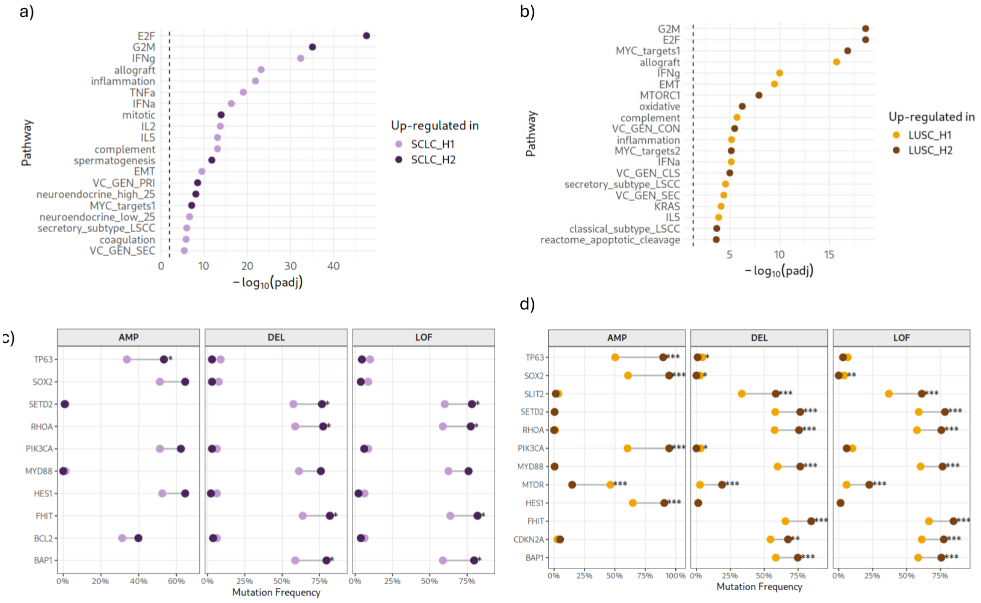


**Fig. S8**: Within-histology structure of the validation cohort. **a**, **b**, Gene set enrichment analysis of the expression comparison between the SCLC subgroups (**a**) and between the LUSC subgroups (**b**) in the validation cohort. Pathways are ordered by $-\log_{10}(\text{padj})$ and colored by the subgroup in which they are up-regulated. **c**, **d**, Alteration frequencies of the top-weighted genes in the SCLC subgroups (**c**) and the LUSC subgroups (**d**) across the amplification (AMP), deletion (DEL), and loss-of-function (LOF) modalities. Asterisks denote a significant difference between subgroups.

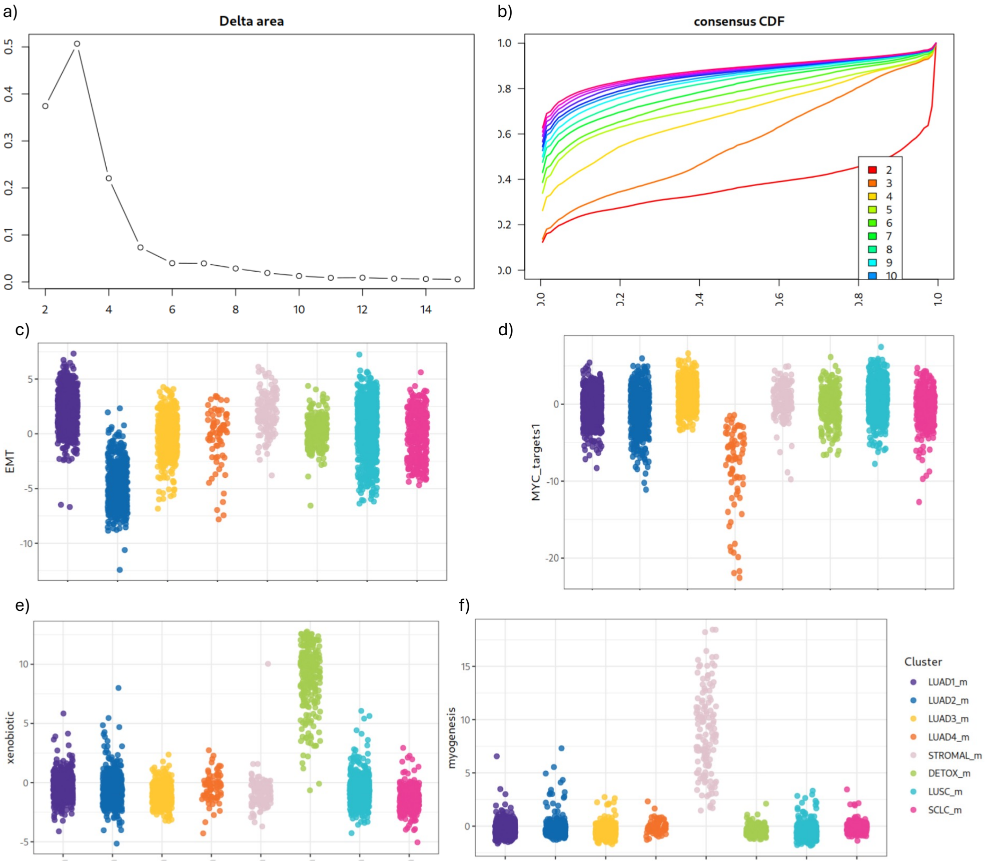


**Fig. S9**: Consensus clustering diagnostics and factor-score distributions across the consensus clusters. **a**, Delta-area plot showing the relative change in area under the consensus cumulative distribution function (CDF) curve for cluster numbers $k = 2$ to 15. **b**, Consensus CDF curves for $k = 2$ to 10, colored by $k$. **c–f**, Distributions of the *EMT* (**c**), *MYC_targets1* (**d**), *Xenobiotic* (**e**), and *Myogenesis* (**f**) factor scores across the eight consensus clusters, colored by cluster.

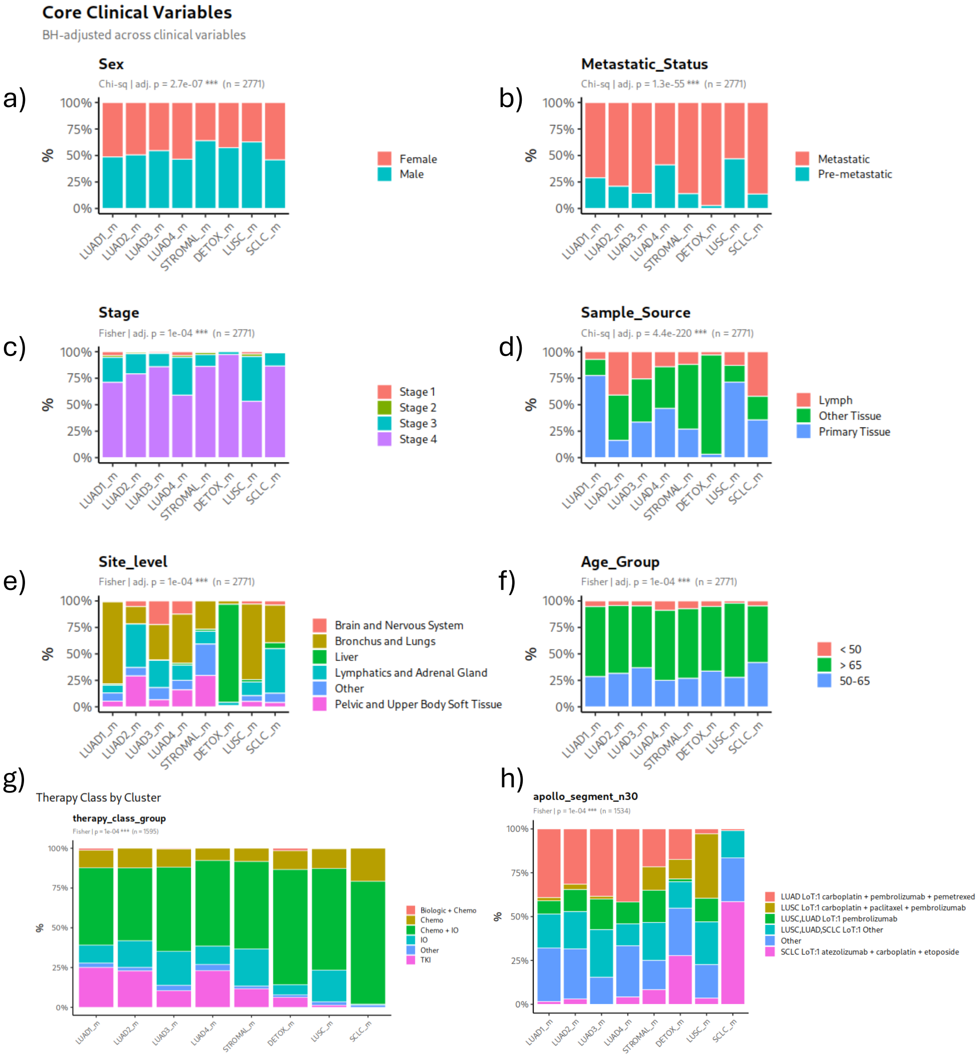


**Fig. S10**: Clinical and treatment characteristics of the consensus clusters. **a–f**, Distribution of sex (**a**), metastatic status (**b**), disease stage (**c**), sample source (**d**), biopsy site (**e**), and age group (**f**) across the eight consensus clusters, shown as the percentage of patients in each cluster. **g**, Distribution of recorded treatment class. **h**, Distribution of first-line treatment regimens, defined jointly by histology and regimen. Each panel is annotated with the test used, the adjusted $p$ value, and the number of patients included. Adjusted $p$ values are Benjamini–Hochberg corrected across the clinical variables shown.

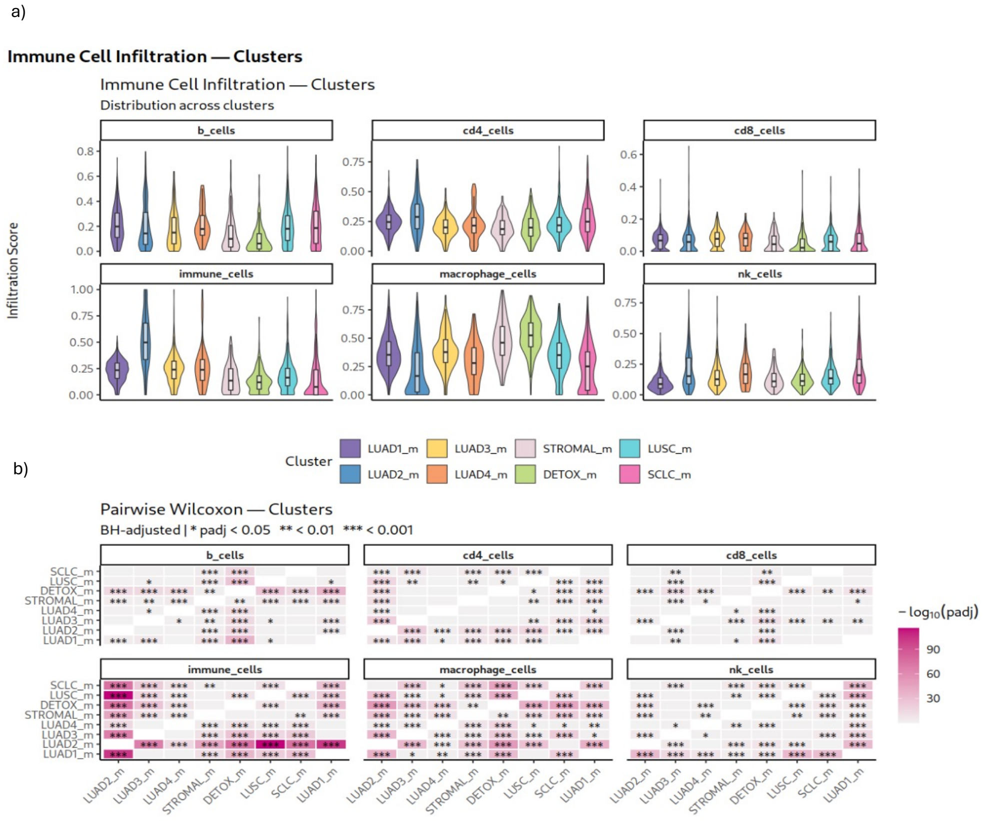



**Fig. S11**: Immune scores across the consensus clusters. **a**, Immune scores from expression-based deconvolution for B cells, CD4 T cells, CD8 T cells, overall immune, macrophages, and NK cells across the eight consensus clusters. **b**, Pairwise Wilcoxon comparison of each immune score between clusters. Tiles are shaded by $-\log_{10}(\text{padj})$ and annotated with significance level (* padj $< 0.05$, ** padj $< 0.01$, *** padj $< 0.001$). Blank tiles indicate comparisons that were not significant after adjustment.

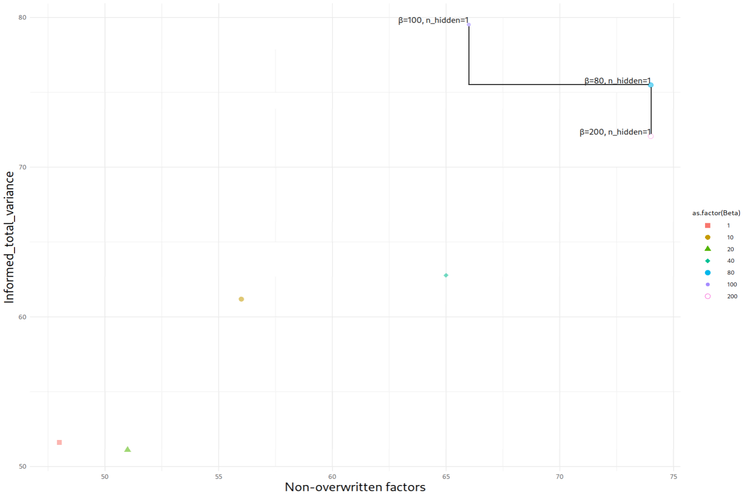


**Fig. S12**: Hyperparameter selection by Pareto front analysis. Each point represents one combination of the gene-set guidance strength $\beta$ and the number of uninformed factors $n_{\text{uninformed}}$, positioned by the number of non-overwritten informed factors (x-axis) and the total variance explained by the informed factors (y-axis). Points are colored and shaped by $\beta$. The green line connects the configurations on the Pareto front, which are labelled with their parameter settings. The selected configuration was $\beta = 100$ with $n_{\text{uninformed}} = 1$.

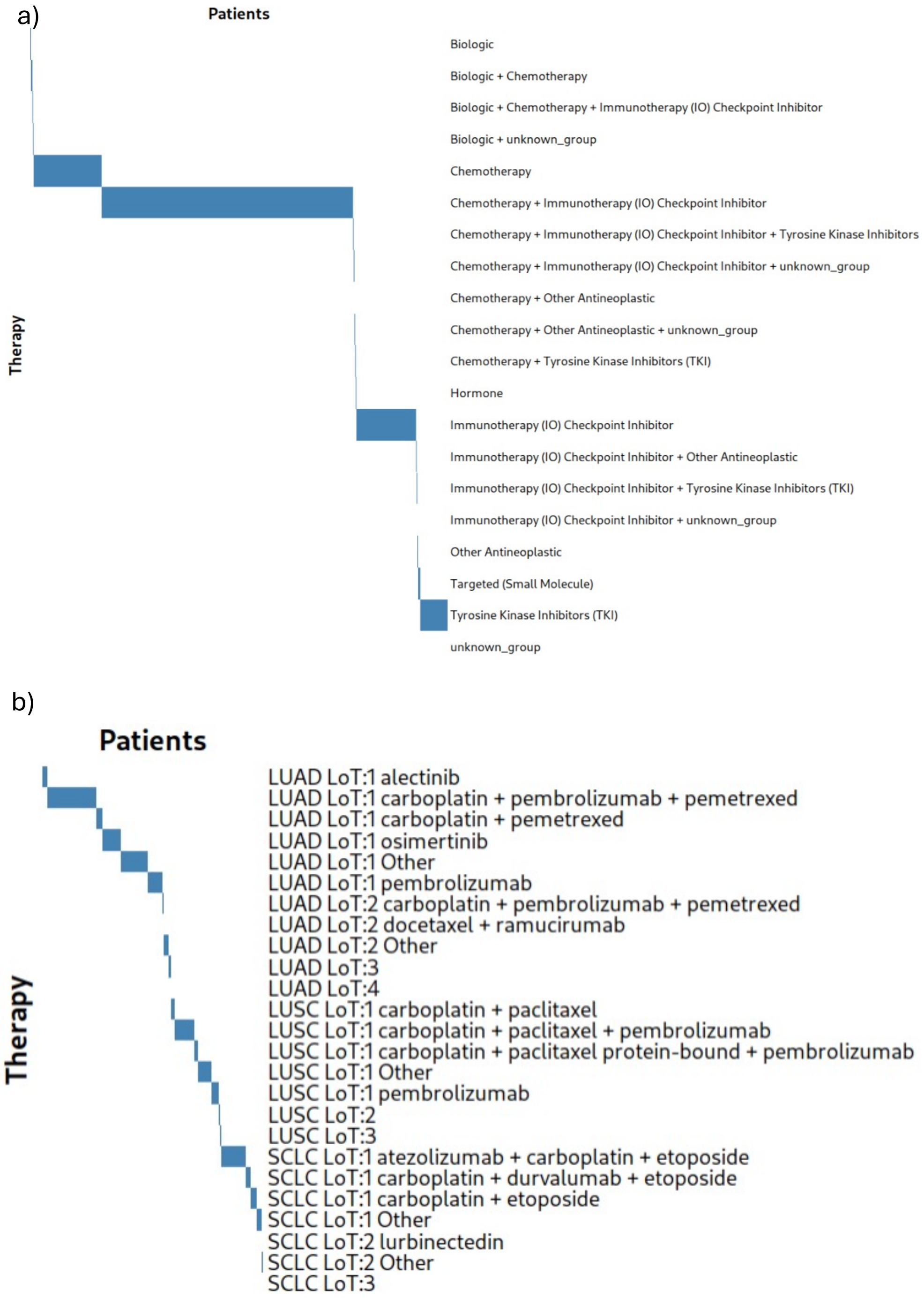


**Fig. S13**: Recorded therapy in the treatment-annotated subset of the discovery cohort. **a**, Patients (columns) ordered by recorded therapy class (rows), with a filled block marking the class each patient received. **b**, The same patients ordered by specific regimen and line of therapy (LoT) within each histology.
